# CATNIP: Scalable and Accurate Phylogenetic Network Estimation using a Neural Network and Iteration

**DOI:** 10.64898/2026.12.28.777124

**Authors:** The-Anh Vu-Le, Ritambhara Singh, Tandy Warnow

**Affiliations:** Siebel School of Computing and Data Science, University of Illinois Urbana-Champaign, 201 N Goodwin Ave, Urbana, IL, 61801, USA

**Keywords:** phylogenetic networks, BROOQS, SNaQ, PhyloNet

## Abstract

**Motivation:** Many methods have been developed for estimating level-1 phylogenetic networks from phylogenomic data under the Network Multi-Species Coalescent model. Of these, CAMUS (Willson and Warnow, ISMB 2026) and BROOQS (Aresti and Mirarab, bioRxiv 2026) are two of the few that can run on large datasets with hundreds of species and thousands of genes. CAMUS first estimates a rooted species tree T from the input gene trees and then uses quartet trees extracted (and then filtered) from the gene trees to determine how to add reticulate edges to T to improve its fit to the gene trees. Yet CAMUS’s design had major aspects that reduce its accuracy: (1) being restricted to producing networks that display the starting tree, (2) the use of an ad hoc technique for filtering quartet trees, and (3) the optimization problem it solves, which leads to overestimating the number of reticulations.

**Results:** Here, we present CATNIP, a new method for phylogenetic network estimation. CATNIP is inspired by CAMUS but changes the design significantly, using both a neural network and iteration, in order to improve the accuracy and overcome the limitations of CAMUS’ design. Our simulation study shows that CATNIP is more accurate than CAMUS and BROOQS, and more accurate and more scalable than SNAQ and PhyloNet-MPL.

**Availability:** CATNIP is available in Github at https://github.com/vltanh/CATNIP.

**Contacts:** The-Anh Vu-Le

## Introduction

Phylogenetic networks are an important model for evolutionary history, since events such as hybridization and introgression can make the tree model inappropriate [15]. Under the standard Network Multi-Species Coalescent (NMSC) model, gene trees evolve under the multi-species coalescent model within a rooted phylogenetic network, and hence are subject to incomplete lineage sorting (ILS) and hybridization, which lead to topological differences between the gene trees. In just the last few years, there has been a large number of papers (some only in preprint servers) describing new methods and mathematical theory for estimating phylogenetic networks under the NMSC [1, 2, 3, 4, 5, 6, 7, 10, 16, 17, 18, 19, 24, 25], but only a few methods can run on datasets with even 50 species and very few can run on hundreds of species and thousands of genes.

CAMUS [27] is one of the phylogenetic network estimation methods that has shown good accuracy on datasets with 100 or more species. CAMUS operates by first estimating a rooted species tree and then adding reticulate edges to the tree to provide a good fit to the input gene trees. In [27], we showed that CAMUS was able to run on much larger datasets than PhyloNet used for maximum pseudolikelihood network estimation [21] (i.e., PhyloNet-MPL). CAMUS was consistently faster and more accurate than PhyloNet-MPL when both were constrained to only add a single edge to the input ASTRAL tree (i.e., treating the ASTRAL tree as a constraint for both methods). On the other hand, on the datasets that were small enough so that PhyloNet-MPL could run without this constraint (26 taxa), PhyloNet-MPL produced more accurate networks than CAMUS, showing the benefit obtained when allowing PhyloNet to explore the space of phylogenetic network topologies.

A different approach to level-1 phylogenetic network estimation is now receiving substantial attention: it first estimates the “Tree of Blobs” (ToB), the unresolved tree formed by collapsing cycles in the phylogenetic network, and then replaces each high-degree node in the Tree of Blobs by a cycle. NANUQ+ [3], NetCS [6], and BROOQS [4] are three examples of such methods, and TOB-QMC [5] is a standard technique for the Tree of Blobs estimation. As shown in [4], BROOQS (which uses TOB-QMC for the Tree of Blobs) provided better accuracy than NetCS and NANUQ+, BROOQS was also shown to be more accurate than CAMUS and SQUIRREL [12] (a method that does not use the same two-stage procedure). BROOQS showed excellent scalability, analyzing datasets with 201 species and 1000 genes within 24h runtime and only 50GB of memory. Overall, BROOQS may be the current leading approach for estimating level-1 phylogenetic networks from multi-gene inputs.

Here we describe CATNIP (CAMUS with Alternative guide Trees and Neural network Inference Pipeline), a new method for estimating level-1 phylogenetic networks from gene trees. CATNIP is inspired by the original CAMUS, but is substantially changed to improve accuracy and computational performance. Instead of using a technique to filter quartet trees, CATNIP uses a neural network to learn quartet tree probabilities and then uses those to define quartet tree weights that can be negative and so allows a new optimization problem for the addition of reticulations to the input tree. CATNIP also enables iteration, which allows it to explore networks that do not display the starting tree. We show that CATNIP is not only more accurate than the original CAMUS but is also more accurate than BROOQS, PhyloNet-MPL, and SNaQ. Moreover, unlike BROOQS and other recent methods for level-1 phylogenetic network estimation, it does not require the estimation of the Tree of Blobs.

In Section 2 we begin with a description of the CAMUS algorithm from [27], identifying the key design aspects that reduce accuracy. We describe our experimental study design in Section 3. The results of the experimental study are provided in Section 4, which includes the design of CATNIP using our training data and comparison to other methods using test data. We end with a discussion and future work in Section 5.

Due to space constraints, additional details about the experimental study (datasets and methods) and additional results are provided in the Supplementary Materials.

## CAMUS: the original algorithm design (and its limitations)

The original CAMUS pipeline (i.e., CAMUS-original) takes as input a set *G* of estimated gene trees and an outgroup species *r*. Let *Q*_*r*_(*N*) denote the set of quartet trees displayed by the rooted network *N*.

The CAMUS-original pipeline has the following steps:

- Step 1: Estimate a species tree for *G* and root it at *r*, thus producing a rooted tree *T*
- Step 2: Compute the multiset *Q* of quartet trees from the gene trees in *G*, and then reduce it to a multiset *Q*^*\**^ (so that there are at most two tree topologies on any four leaves) using a heuristic rule (given below).
- Step 3: Add a minimal set of reticulate edges to *T* , producing rooted network *N* that is level-1, such that |*Q*_*r*_(*N*) *∩ Q*^*\**^| is maximized (see definition above).

### Comments

We now explain how these steps constrain the accuracy that can be achieved, and so inspire our design of CATNIP, described in Section 4.1.

Step 1 is implemented in CAMUS-original using ASTRAL, but other approaches can be used, including Tree-QMC [11]. Given that the ASTRAL and Tree-QMC trees may not be displayed by the true network [7], limiting the returned network to only adding edges to the input tree is likely to have limited accuracy compared to methods that can explore network space. *In CATNIP, we use iteration to allow us to change the starting tree in each iteration, and so explore networks that are built on different trees than the input ASTRAL tree*.

The motivation for Step 2 is the theorem that for every level-1 phylogenetic network and every four leaves, there are at most two quartet trees that are displayed in the network [24]. CAMUS-original uses a simple heuristic for Step 2, as follows. First, we assume that a parameter 0 *< t <* 1 is set. Then, for a set *A* of four leaves, we let *q*_1_, *q*_2_, *q*_3_ be the three quartet trees on *A*. We let *f*_*i*_ be the frequency of quartet tree *q*_*i*_ in *Q* and assume *f*_1_ *≥ f*_2_ *≥ f*_3_. Then, *q*_1_ is always included in *Q*^*\**^ and *q*_3_ is never included in *Q*^*\**^. Finally, *q*_2_ is included in *Q*^*\**^ if and only if *f*_2_ *− f*_3_ *≥ t*(*f*_2_ + *f*_3_). The default value for *t* was set to 0.5 in [27], which leads to the rule being *f*_2_ *≥* 3*f*_3_ for *q*_2_. This is an ad hoc rule, and likely one could miss many displayed quartet trees or include quartet trees that are not displayed. *In CATNIP, we explore a very different approach that is not based on filtering quartet trees*.

Step 3 is how CAMUS-original decides how many reticulations to add; this optimization problem can be solved exactly using dynamic programming, as shown in [27]. However, the optimization problem solved in this step does not penalize increasing the number of reticulations as long as doing so increases the number of displayed quartets and still produces a level-1 network. Thus, this step within CAMUS has the potential to lead to adding too many reticulations, a property of CAMUS that has been noted in [6] and [4]. *In CATNIP, we use a neural network model to learn quartet tree probabilities and then define quartet tree weights that can be negative; this lets us redefine the optimization problem used by CAMUS to add reticulations to its starting tree to address CAMUS’ overestimation problem*.

## Experimental study design

### Datasets

We used several sources of simulated network and gene tree data for the study. The input to the phylogenetic network estimation methods is always a set of estimated gene trees as well as an outgroup species. Below we describe how we generate the sequence data for each dataset.

#### Training data

To generate training data for the neural network model, we used the same procedure as in the original CAMUS publication while varying their generative parameters. The process takes several steps:

1. We first used SiPhyNetwork (version 1.1.0) [14] to generate the species networks and add the outgroup.
2. We then multiplied all network edge lengths by a scalar (to adjust the ILS level) and simulated 1000 gene trees for each dataset from the adjusted network using PhyloCoalSimulations (version 1.0.0) [9].
3. Finally, we evolved sequences of length 500 down the gene trees using INDELible (version 1.03) [8] under GTR+Γ without insertion or deletion.

The generative parameters for each step were randomly selected within ranges specified by a configuration denoted by *N*_0_*G*_0_*S*_0_ (more details in the Supplementary Materials). The ranges were chosen to vary around the generative parameters in the CAMUS paper [27] or close to them. A total of 100 datasets (containing the true network, true gene trees, and true sequence alignments) were generated on 25 ingroup taxa. We then estimated gene trees for each sequence alignment using IQ-TREE3 (version 3.0.1) [28] under the GTR+Γ model.

#### Validation data

To evaluate and compare different CAMUS learned variants (Experiment 1), we generated the validation data using the same procedure as in generating the training data. We generated 50 datasets under the *N*_0_*G*_0_*S*_0_ configuration and another 50 datasets under the *N*_1_*G*_1_*S*_1_ configuration. The ranges in the latter configuration are either in the lower or higher band of the ranges in the former configuration, to emphasize variability. More details are in the Supplementary Materials.

#### Test data

We have three sources for test data.

- Held-out test data: We again used the same procedure as in generating the training data. Here, we generated 50 datasets under the *N*_1_*G*_1_*S*_1_ configuration and 50 datasets under the *N*_1_*G*_2_*S*_2_ configuration; the latter contains lower and higher bands than the former (so even further out compared to *N*_0_*G*_0_*S*_0_).
- Datasets from the CAMUS publication [27]: The data were generated using the same procedure as above with fixed values in the center or close to the ranges of the training data (configuration *N*_0_*G*_0_*S*_0_) and without scaling the branch lengths of the generated network (i.e., have only one ILS level). The original CAMUS publication only has IQ-TREE gene trees for a part of the dataset (20 for datasets with 15 and 25 ingroup taxa); thus, we estimated new IQ-TREE gene trees for the rest (another 30 for those datasets, and 50 for datasets with 50, 100, 150, and 200 ingroup taxa).
- Datasets from the BROOQS publication [4]: The data has two sets; both come with IQ-TREE estimated gene trees (so we do not compute our own). In the first set, called Varying ILS, there are four sets with different branch-length multipliers to achieve four ILS levels. In the second set, called Varying ILS + GTEE, there are four sets that are combinations of low or high ILS and sequence length (100 or 1000).

### Phylogenetic network estimation methods

We compare our proposed methods to SNaQ (version 1.2.1), PhyloNet-MPL (version 3.8.2), and BROOQS (version 0.1.0). Of these, only BRQOOS scales to 50 species given 24 hours of runtime. We use ASTRAL-IV (v, 1.23.4.6) to compute a starting tree, which is given as input to SNaQ, PhyloNet-MPL, and all CAMUS variants. For BROOQS, we compute the ToB using TOB-QMC (from TREE-QMC 4.1.5) [5] from the same ASTRAL tree and using *α* = 10^*−*7^, *β* = 0.95, the defaults for these parameters. We root the SNaQ network at the outgroup species.

#### Accuracy criterion

In a rooted tree, a cluster is a group of species descended from a given node. In a rooted network, the softwired clusters are the clusters of the displayed rooted trees. Let *T* and *P* be the true and inferred softwired cluster sets (induced by the true and inferred network, respectively). False negative (FN) and false positive (FP) are defined as 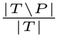 and 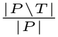. The softwired error reported is the average of these two values; in the Supplementary Materials we show FN and FP separately.

#### Computational performance

We re-implemented the CAMUS algorithm using C++ to improve computational performance, and use this version in all our CAMUS varians. We benchmarked all methods using single-threaded execution on a single core of an AMD EPYC 7713 CPU, with a 32GB RAM and 23h50m limit. Runtime for each method is measured after the ASTRAL tree computation (since all methods use the ASTRAL tree). For CATNIP, the training time totalled 13 minutes (see Supplementary Materials for additional details). We measure the peak memory usage across the run and the peak disk usage sampled at 5-second intervals.

## Results

### Experiment 1: Designing CATNIP

We begin by describing our neural network approach for learning quartet tree probabilities, which we then use in two different ways to modify the CAMUS design.

#### Neural Network Approach

The top row of Figure 1 shows the true inclusion indicator for all four-taxon sets found in the training data. There is a dense band near the left edge of the triangle where the most frequent topology is mostly included, while the second-most and least frequent topologies are mostly not included. The decision boundary set by default in the original CAMUS does not capture this band correctly; consequently, it filters more displayed second-most frequent topologies than necessary. A natural and simple fix is to design a machine learning model, notably a neural network, to learn a better filtering rule (which of the three topologies should not be included given their frequencies) in a supervised manner from simulated data. The neural network takes as input the three sorted frequencies (*f*_1_, *f*_2_, *f*_3_) (*f*_1_ *≥ f*_2_ *≥ f*_3_ and *f*_1_ + *f*_2_ + *f*_3_ = 1) corresponding to the three binary quartet trees of a four-taxon set. The output is a three-tuple of probabilities (*p*_1_, *p*_2_, *p*_3_) *∈* [0, 1]^3^ corresponding to the estimated inclusion probabilities, one for each topology. In this design, there is no constraint on the relationship between the three output values: they do not have to sum to 1, and it is possible, although unlikely (since the training data will not have these cases by design), that all three topologies have probabilities below (above) 0.5. The neural network architecture is a shallow one: 1 hidden layer with 8 ReLU hidden units. See the Supplementary Materials for additional details on how the neural network was trained.

**Figure 1.**
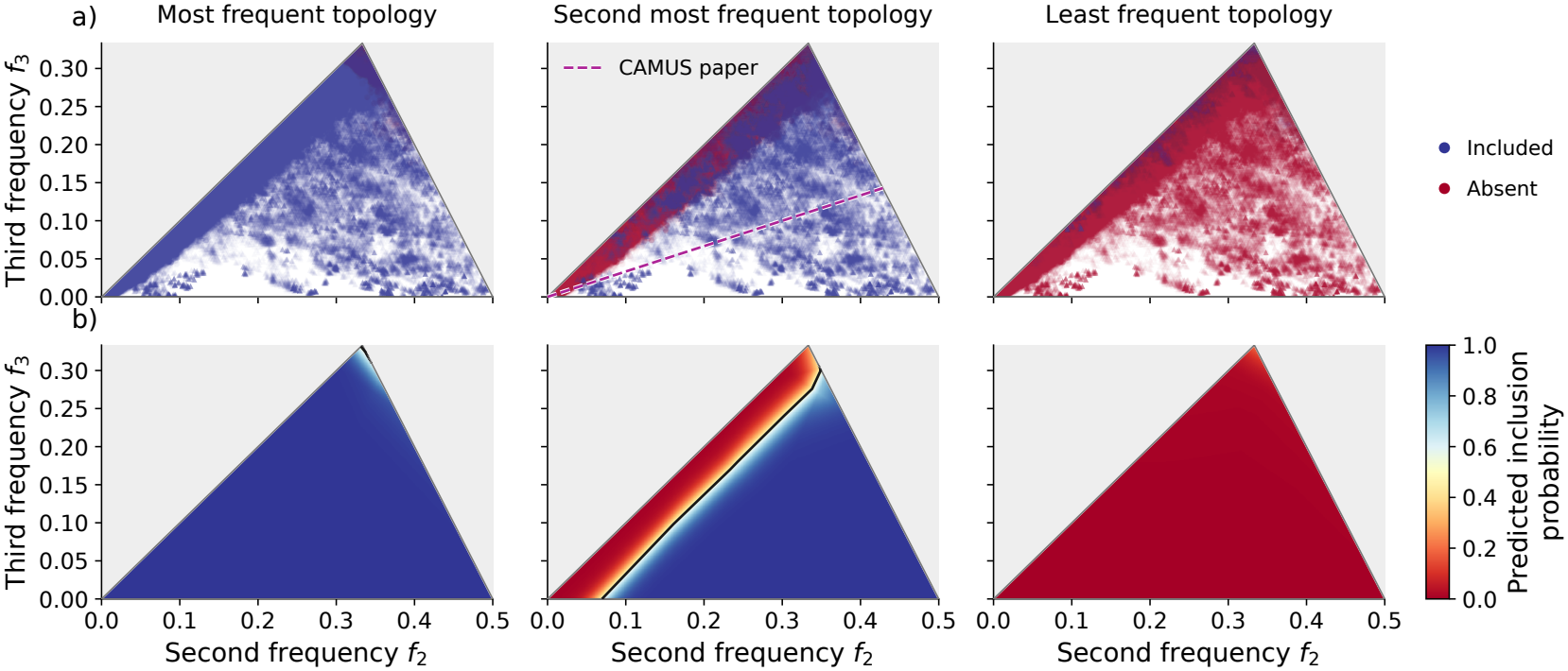
Experiment 1: (a) Inclusion indicator for all quartet tree frequencies, (b) Learned inclusion probability using a neural network model. The figure shows the training data (100 networks, 26 taxa). The *x* and *y*-axes are the input second-highest and lowest frequencies (the highest frequency is the complement of their sum). Each point in a cell of (a) is a quartet tree topology. The dashed red line in the top-center cell is the decision boundary set as default for the quartet filtering in the original CAMUS: anything above the line is filtered. The solid black line in each bottom cell is the decision boundary at threshold 0.5 for the predicted inclusion probability.

The learned probabilities can be considered in the following way: for each (binary) quartet tree *t* being the *i*-th topology (*i* ∈ {1, 2, 3}) in the 4-taxon set with sorted frequencies (*f*_1_, *f*_2_, *f*_3_), we can define *p*(*t*) to be the output *p*_*i*_ of the neural network on (*f*_1_, *f*_2_, *f*_3_). Thus, *p*(*t*) is the learned probability that the quartet tree *t* will be displayed in the true rooted level-1 phylogenetic network *N* (equivalently, displayed in one of the rooted trees in the true network *N*). As shown in Figure 1, the learned decision boundary more correctly captures the filtering, although it still filters out correctly displayed quartets. We use the learned quartet tree probabilities (as indicated in Figure 1) in two ways–CAMUS-LQF and CAMUS-LQW–as we now describe.

CAMUS-LQF (learned quartet filtering) is close to CAMUS-original: it builds a set *Q*^*\**^ of filtered quartet trees and then uses the same original optimization problem to add the reticulation edges. The difference between CAMUS-LQF and CAMUS-original is that the set *Q*^*\**^ built by CAMUS-LQF contains only those quartet trees *t* for which *p*(*t*) *>* 0.5. As seen in Figure 1, CAMUS-LQF is expected to be more accurate than CAMUS-original, because it does a more accurate job of filtering.

In CAMUS-LQW, we define the weight of a quartet tree *t* to be 2*p*(*t*) *−* 1, where *p*(*t*) is its learned probability. Thus, a quartet tree *t* will have positive weight if and only if *p*(*t*) *>* 0.5. In CAMUS-LQW, we add edges to *T* , seeking the level-1 phylogenetic network with the largest weight, i.e.,

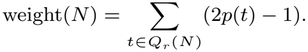

Recall that *Q*_*r*_(*N*) denotes the set of quartet trees displayed by the rooted network *N* . Hence, this approach may penalize for adding edges whose addition displays quartet trees with negative weights.

### Iteration

We present an iterative approach (see Supplementary Materials Section 4.1.1 for pseudocode) and describe it for use with CAMUS-LQW (although it could be used with other CAMUS variants). The idea is to propose new rooted guide trees from the network obtained in the previous iteration. Given a rooted guide tree *T* , CAMUS-LQW produces a rooted level-1 network *N* that includes *T* as one of its displayed trees. Each cycle in *N* is obtained by CAMUS-LQW subdividing an edge in *T* and adding a new reticulate edge between the introduced vertices; thus, the hybrid node in each cycle in *N* has indegree two, with one of its incoming edges from *T* and the other the “added edge” (i.e., the reticulation edge added by CAMUS-LQW). In order to derive a new tree (which will be given as input in a subsequent iteration of CAMUS-LQW), we remove one of the two edges incident to the hybrid node in each cycle, and we do this in such a way that we ensure that we obtain a tree *T* ^*′*^ *≠T* . Specifically, we remove the added edge for all but one cycle, and we remove the edge from *T* for one cycle. (Note that this is equivalently an SPR move on *T* .) In each pass, we run CAMUS-LQW on the obtained guide trees in an arbitrary order, subject to the remaining budget (at most five runs, including *T* , in this experiment). If the best resulting network strictly improves the current network’s total displayed-quartet weight, we use the network to generate more guide trees and iterate; otherwise, we stop. We return the network with the largest weight obtained throughout the process.

### Comparing the new variants of CAMUS for accuracy

We use the validation data to study the different CAMUS variants, each of them used with all quartets. This comparison (Table 1) shows that CAMUS-LQF is more accurate than CAMUS-Original, CAMUS-LQW is more accurate than CAMUS-LQF, and CAMUS-LQW+iter is more accurate than CAMUS-LQW. Furthermore, both aspects of the CAMUS-LQW+iter design (LQW and iteration) contribute to the accuracy advantage.

**Table 1.**
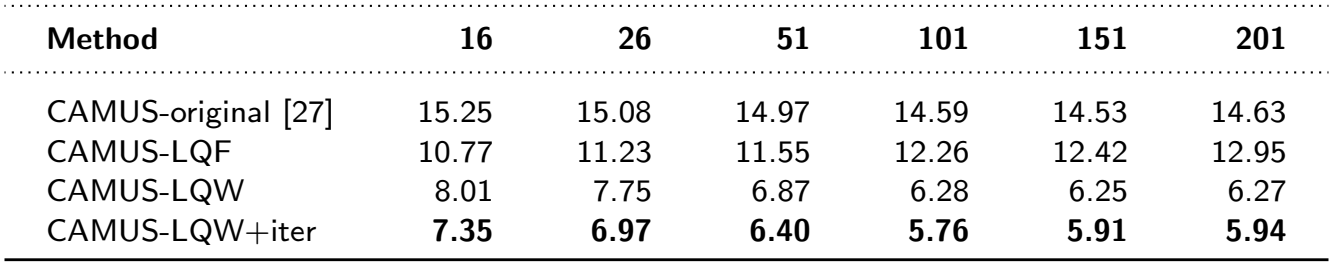
Experiment 1: Average softwired error for CAMUS variants on the validation data.

| **Method** | **16** | **26** | **51** | **101** | **151** | **201** |
|---|---|---|---|---|---|---|
| CAMUS-original [27] | 15.25 | 15.08 | 14.97 | 14.59 | 14.53 | 14.63 |
| CAMUS-LQF | 10.77 | 11.23 | 11.55 | 12.26 | 12.42 | 12.95 |
| CAMUS-LQW | 8.01 | 7.75 | 6.87 | 6.28 | 6.25 | 6.27 |
| CAMUS-LQW+iter | **7.35** | **6.97** | **6.40** | **5.76** | **5.91** | **5.94** |

We summarize this with the following pseudocode for CATNIP.

#### Pseudocode for CATNIP

We assume that the number *I* of iterations is specified in advance. We also assume that the input set *G* and outgroup species *r* are given. (If no outgroup species is given, then the starting tree computed in Step 1 will need to be rooted using some technique other than outgroup rooting.)

- Step 0 (training): Train a neural network *F* : Δ → [0, 1]^3^ (where Δ = {(*f*_1_, *f*_2_, *f*_3_) *∈* [0, 1]^3^ : *f*_1_ *≥ f*_2_ *≥ f*_3_, *f*_1_ + *f*_2_ + *f*_3_ = 1}) on simulated data, producing probabilities *p*(*t*) for every binary quartet tree *t*.
- Step 1: Estimate a species tree for *G* and root it at *r*, thus producing a rooted tree *T*_1_
- Step 2: Extract the multiset *Q* of quartet trees from the gene trees in *G*, and then weight every quartet tree *t* by 2*p*(*t*) *−* 1, where *p*(*t*) is obtained using *F*.
- Step 3: Run the modified version of the dynamic programming algorithm from CAMUS-original on *T*_1_, the initial guide tree, but where the modification is so that the sought-after network is level-1 and has maximum total quartet tree weight (i.e., maximizing the total of the displayed quartet tree weights), to obtain *N*_1_. If *N*_1_ = *T*_1_, we return *N*_1_.
- Step 4: Initialize the current pair (*T, N*) *←* (*T*_1_, *N*_1_), the best pair (*T* ^*⋆*^, *N* ^*⋆*^) *←* (*T*_1_, *N*_1_), and the count *b ←* 1.
- Step 5: While *b < I*:
  - Step 5.1: We generate a rooted guide tree for each cycle of *N* , ensuring that each is different from *T* , the current guide tree, and from each other. To derive a tree from *N* and a chosen cycle *γ* of *N* with hybrid node *v*, we delete the edge incoming to *v* that was in *T* and keep the other edge; for all other cycles, we do the opposite (i.e., delete the new edge and keep the original edge). This produces a tree *T* ^*′*^ *≠T* that is displayed by *N* , and by design will be different from every other tree created in this step.
  - Step 5.2: In arbitrary order, stopping when *b* = *I*, we run the dynamic programming algorithm from CAMUS-original, modified to optimize for the total quartet weight, on each rooted tree produced in the previous step. We increment *b* for each tree processed. If we find a network *N* ^*′*^ with a larger weight than *N* ^*⋆*^, then we update *N* ^*⋆*^ *← N* ^*′*^ and *T* ^*⋆*^ *← T* ^*′*^, where *T* ^*′*^ is the guide tree used to derive *N* ^*′*^.
  - Step 5.3: If *N* ^*⋆*^ has a larger weight than *N* , we set (*T, N*) *←* (*T* ^*⋆*^, *N* ^*⋆*^). Otherwise, the loop terminates.
- Step 6: Return *N* ^*⋆*^.

### Experiment 2: Comparison to SNaQ and PhyloNet-MPL

In [27], the comparison between CAMUS-original, SNaQ [20], and PhyloNet-MPL [21] (i.e., PhyloNet used as a heuristic for maximum pseudolikelihood) suggested that SNaQ was only able to complete on the 16-taxon datasets, and there it had poorer accuracy than PhyloNet-MPL and CAMUS-original. Subsequently, the authors discovered that SNaQ was rooted suboptimally. Furthermore, rooting at the outgroup made SNaQ the most accurate method on the 16-taxon datasets^1^.

Here we examine the relative performance between SNaQ (properly rooted), PhyloNet-MPL, CAMUS-LQW, and CAMUS-LQW+iter on the CAMUS 16-taxon datasets (15 ingroup taxa and one outgroup). Each method is given the true number of reticulations as a cap on the number of cycles to allow in the output level-1 phylogenetic network. As seen in Table 2, CAMUS-LQW+iter has the best accuracy on these datasets, with both the neural network (LQW) approach and iteration contributing to the improvement.

**Table 2.** Experiment 2: Softwired error (averages) on the 50 16-species datasets from the CAMUS publication for SNaQ, PhyloNet-MPL, CAMUS-LQW, and CAMUS-LQW+iter. These data are divided into sets based on the number *k* of reticulations in the true network. All methods are given the correct number of reticulations and use this as an upper bound.

| **Method** | **k=1 (42)** | **k=2 (8)** |
|---|---|---|
| SNaQ [20] | 5.88 | 7.99 |
| PhyloNet-MPL [21] | 6.85 | 7.40 |
| CAMUS-original [27] | 12.92 | 16.50 |
| CAMUS-LQW | 7.28 | 6.58 |
| CAMUS-LQW-iter | **5.32** | **5.53** |

### Experiment 3: Comparing to BROOQS

*Computational performance* Figure 2 compares two ways of running BROOQS (i.e., with ToB(exh) or ToB(3f1a)) to CAMUS-LQW and CAMUS-LQW+iter, using the held-out test data with 16 to 201 species, each with 1000 gene trees.

**Figure 2.**
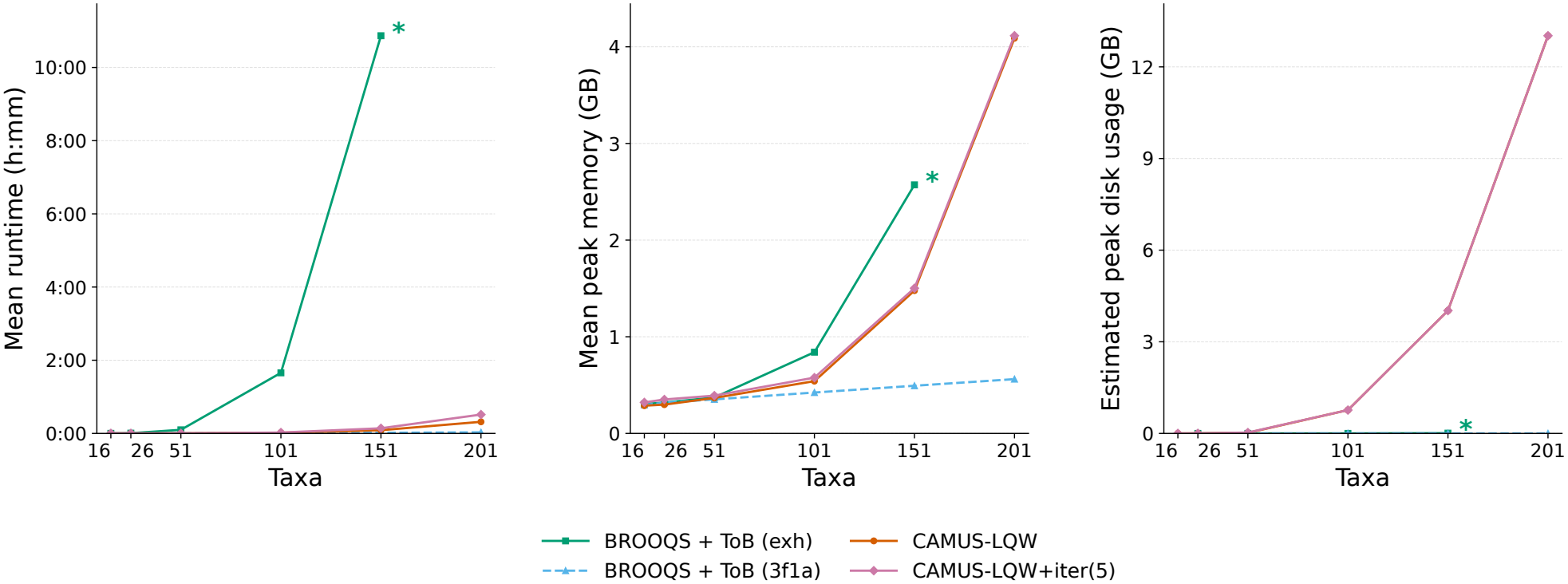
Experiment 3: Runtime, memory usage, and disk usage for two ways of running BROOQS and two ways of running CAMUS-LQW on a subset of the held-out test data with 16 to 201 species. For all methods, from 16 to 201 taxa, the numbers of matched runs are 9, 11, 12, 13, 13, and 14, respectively. There is an exception at 151 species for BROOQS + ToB(exh), marked by the asterisks: it is the average of 2 runs. Each dataset has 1000 gene trees.

Unsurprisingly, BROOQS+ToB(3f1a) (which uses quartet sampling) is the fastest, finishing in under 3 minutes, even on the dataset with 200 species. BROOQS+ToB(exh) is the slowest: in our experimental run on 2 datasets, it on 151 species took 10h52m on average; additionally, it did not complete on 201 species within the time limit of 23h50m. It also used more memory than CAMUS-LQW methods. The second slowest method is CAMUS-LQW+iter, which finishes on the largest dataset (201 species and 1000 gene trees) in 29 minutes, while CAMUS-LQW finishes in 19 minutes; both CAMUS-LQW and CAMUS-LQW+iter use less than 5GB of memory.

Experiments 1–3 show that CAMUS-LQW+iter has the best accuracy of the new CAMUS variants and is fast enough to use on the datasets with 201 species and 1000 gene trees. Therefore, we use CAMUS-LQW+iter as the default for CATNIP and explore it in comparison to BROOQS in the remaining experiments. However, BROOQS+ToB(exh) is too computationally expensive to run on datasets with 151 species, and hence we switch to quartet sampling using 3f1a for inputs with more than 100 species.

#### Results on datasets with at most 100 ingroup species

Results on the datasets (see Supplementary Materials) with at most 100 ingroup species show that the two methods are more or less tied in most cases, but with a slight advantage to CAMUS-LQW+iter, which has generally lower average softwired error in all conditions other than the held-out test data where they are too close to consider one to be more accurate than the other. The largest difference between the two methods is observed on the BROOQS ILS+GTEE data with high ILS and short sequences, where CAMUS-LQW+iter has about 10.4% average error and BROOQS has about 13.8% average error.

#### Results on datasets with at least 150 ingroup species

On the datasets with more than 100 ingroup species, CAMUS-LQW+iter has an accuracy advantage over BROOQS (Fig. 3). CAMUS-LQW+iter is visibly more accurate than BROOQS on the BROOQS ILS data, the BROOQS ILS+GTEE data, and the CAMUS data, and the two methods are essentially tied on the held-out test data (where both methods have substantially higher error).

**Figure 3.**
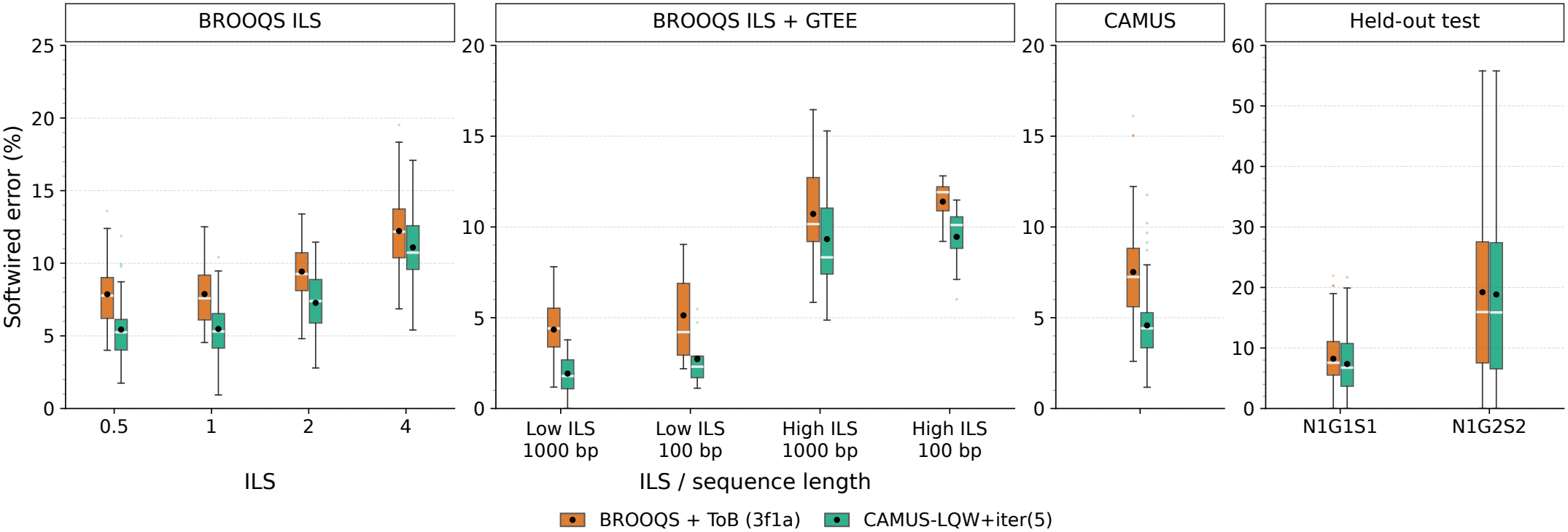
Experiment 3b: Softwired error for BROOQS vs CAMUS-LAW+iter on datasets with more than 100 ingroup species.

#### Accuracy with respect to number of reticulations

As shown in Table 3 (see also Supplementary Materials Figs. S6 and S7), the number of reticulations produced by CAMUS-LQW+iter is typically slightly more accurate at estimating the number of reticulations than TOB-QMC (used by BROOQS). In contrast, Figure S2 shows that capping either CAMUS-Original or CAMUS-LQF by the number of reticulations found by TOB-QMC does improve their accuracy, suggesting that CAMUS-LQF and CAMUS over-estimate the number of reticulations.

**Table 3.** Average differences in reticulation count between BROOQS+ToB and CAMUS-LQW+iter. Positive values indicate over-estimation, negative values indicate under-estimation. The better value (closer to 0.0) is in boldface.

|  | BROOQS data |  | CAMUS | Held-out test |  |
| Method | ILS | ILS+GTEE |  | *N*<sub>1</sub>*G*<sub>1</sub>*S*<sub>1</sub> | *N*<sub>1</sub>*G*<sub>2</sub>*S*<sub>2</sub> |
|---|---|---|---|---|---|
| *Small to moderate (n* = 15, 25, 50, 100*); BROOQS uses ToB(exh)* |  |  |  |  |  |
| BROOQS+ToB | −0.325 | −0.273 | −0.165 | −0.824 | −1.020 |
| CAMUS-LQW+iter | **−0.033** | **−0.064** | **−0.040** | **−0.764** | **−0.847** |
| *Large (n* = 150, 200*); BROOQS uses ToB(3f1a)* |  |  |  |  |  |
| BROOQS+ToB | +0.905 | +1.027 | +1.780 | **−0.020** | −0.717 |
| CAMUS-LQW+iter | **+0.804** | **+0.946** | **+0.330** | +0.100 | **−0.293** |

#### Summary

Overall, these results show that CAMUS-LQW+iter is typically more accurate than BROOQS on the datasets with more than 100 ingroup species on the BROOQS and CAMUS datasets, and the two methods are essentially tied on the held-out test data. The likely explanation for this larger improvement is that BROOQS constructs the Tree of Blobs using the 3f1a quartet sampling technique on these large datasets, instead of exhaustive (which looks at all quartets), due to the excessive runtime for exhaustive.

### Experiment 4: Analysis of the Jarvis *et al*. Avian dataset

We computed level-1 phylogenetic networks using CAMUS-LQW+iter and BROOQS for the Avian Phylogenomics Project dataset [13], which contains *∼*14,000 maximum likelihood gene trees on 48 bird species. Both methods produced networks with one reticulation. However, they produced very different networks: The CAMUS-LQW+iter network had a small cycle but the BROOQS network had a cycle of length 44 connecting two very distant species by a hybridization event. This large cycle in the BROOQS network is the consequence of the ToB computed using TOB-QMC having a polytomy of size 44 (see Figure S9).

See Supplementary Materials for full details.

## Discussion

CATNIP (i.e., CAMUS-LQW+iter) is a new method for estimating level-1 phylogenetic networks from multi-locus datasets of estimated gene trees. CATNIP uses a neural network to learn quartet tree probabilities (the LQW method) and also iteration to enable it to find networks that do not display the ASTRAL tree provided as input. CATNIP is much more accurate than the original version of CAMUS, and that both modifications contribute to the improvement in accuracy. CATNIP is also more accurate than PhyloNet-MPL and SNaQ (two well-established methods based on maximum pseudolikelihood) as well as more accurate than BROOQS, one of the current methods that operates by first estimating the ToB and then replacing each polytomy by a cycle.

One of the major benefits of CATNIP is that it does not depend on estimating the Tree of Blobs. TOB-QMC depends on parameters *α* and *β*, and although default values are available, for best accuracy they are selected separately for each dataset through parameter tuning [5]; these approaches do not guarantee statistical consistency (see discussion in [19]), and all proofs of statistical consistency assume gene trees without any estimation error. Another challenge in using TOB-QMC is its tendency to produce large polytomies under some conditions, as noted in [4] and also in our own analysis of the Avian phylogenomics project dataset. Most other methods for estimating the Tree of Blobs present similar challenges [19]. On the other hand, a very recent preprint [19] describes ECToBlob, a statistically consistent method (assuming true gene trees) for estimating the Tree of Blobs with an explicit protocol. ECToBlob is much slower than other methods for Tree of Blobs estimation (hours on 100 species) and has not yet been evaluated on estimated gene trees; hence, it may not be suitable for large real-world datasets. Future work will need to investigate this.

The goal of this study was to develop a method with very high accuracy and scalability for phylogenetic network estimation given estimated gene trees, and our study demonstrates this for CATNIP. Future work will explore additional ways to improve accuracy, for example through a more sophisticated machine learning model using additional features. We will also explore the use of quartet sampling to allow CATNIP to scale to much larger numbers of species, without using divide-and-conquer approaches. Finally, analyses of additional biological datasets will provide new insights into the performance of this type of approach.

## Abbreviations

TOB: 

## Supplementary Materials

### Data availability and software

The full training, validation, and held-out test data (along with the generation scripts) can be found on the Illinois DataBank [22]. The data also include the estimated IQ-TREE gene trees and the corresponding ASTRAL guide trees on the CAMUS dataset.

The C++ implementation of CATNIP and the different CAMUS variants studied here is at the CATNIP GitHub repository [23].

### Data generation

The data generation scripts can be found on the Illinois DataBank [22].

#### Configurations

Exact sampled generative parameters can be found in [22] (`cases.zip`). Here, we describe the sampling process.

Table S1 (top) gives three different configurations for ranges from which the generative values are sampled. We used stratified sampling on a logarithmic scale.

1. We first divide the range into bins with equal width on the log scale.
2. We then randomly assign the bins to datasets. Assignments are shuffled independently for each parameter.
3. Finally, each parameter is drawn log-uniformly from the assigned bin.

Table S1 (bottom) gives the baseline value for the death and hybridization rates, which will be scaled up or down based on the drawn *μ/μ*_0_ and *ν/ν*_0_ values.

Due to random shuffling of bins, some combinations of parameters failed to produce a complete dataset. Two main obstacles are: (1) the death rate can be higher than the birth rate, which leads to extinction of all species, and (2) the substitution rates can be too low. For example, this explains the 3 missing cases in the validation collection of datasets with 150 ingroup taxa.

#### Other network generation constraints

For each collection (training, validation, and held-out test), there is an equal number of networks with 0, 1, 2, and 3 reticulations (achieved by filtering out networks that do not have the desired number of reticulations). We also filter out networks that are not level-1.

### Training procedure

Training used 100 simulated networks with 25 ingroup taxa and one outgroup. Each network comes with IQ-TREE estimates from 1000 loci of 500 sites. We included all 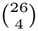 four-taxon sets per network, yielding 1.495*M* training examples. In case of a tie in frequencies (e.g., an input can be (0.6, 0.2, 0.2) with target (1, 1, 0)), we add another row to account for permutation issue (e.g., a row with the same input but target (1, 0, 1)). All distinct input rows are weighted equally in total; thus, if there are multiple rows with the same input, the sample weights are divided equally between them.

We minimized binary cross-entropy with L2 regularization (with weight 10^*−*4^) using full-batch L-BFGS-B. The gradient is computed with PyTorch’s automatic differentiation, while SciPy supplies the L-BFGS-B optimizer.

#### Training time

On an exclusively allocated AMD EPYC 7713 node:

- The training-table preparation (computing and aggregating inputs and ground-truth outputs from the training datasets) takes around 10 minutes.
- Convergence happened after 635 iterations, taking around 3 minutes.

### Optimized implementation

We re-implemented CAMUS in C++ with optimizations and added OpenMP parallelization. Completed matched benchmarks produced identical phylogenetic network outputs between the Go and C++ implementations.

One important implementation change, also used in CAMUS-LQF and CAMUS-LQW, concerns quartet counting. The Go implementation enumerates the displayed quartets of each gene tree and stores them in a per-tree hash map before merging into shared maps. Our C++ implementation enumerates four-taxon sets directly, determines their topology for each gene tree using precomputed matrices of pairwise tree-distances (i.e., number of edges on the path between two taxa), and updates counters in a contiguous array. This avoids per-tree hash maps and map merging, reducing hashing and allocation overhead while improving memory locality. Figure S1 shows the runtime and memory improvement.

The quartet counting step can be parallelized to improve speed while preserving the result. The C++ implementation allows distributing the four-taxon sets to multiple threads, allowing concurrent updates. Table S2 shows the runtime improvement with parallelization.

### Running other methods

The scripts and exact commands used to run other methods can be found in CATNIP/misc [23].

#### BROOQS

The Tree of Blobs is computed using TOB-QMC [5] in its default setting for *α* and *β* (*α* = 10^*−*7^, *β* = 0.95). We give it an ASTRAL tree that we compute, and we use quartets (exh) or sampled quartets using 3f1a when the number of species is above 100. There is no parallelism for running BROOQS. BROOQS can fail at finding a valid rooting (where the root is not in any hybrid component); there was one failed case on the BROOQS dataset.

#### SNaQ

We specified the outgroup when running SNaQ and explicitly rooted the resultant network at the outgroup for the softwired error computation. We ran 32 searches using 4 sequential batches of 8 search processes (each using 4 threads).

#### PhyloNet-MPL

PhyloNet-MPL needs rooted gene trees as its input; we root each estimated gene tree using the outgroup.

### Additional discussion regarding results on simulated datasets

We provide comparisons between CAMUS variants, focusing on CAMUS-LQF, CAMUS-LQW, and CAMUS-LQW+iter. Tables S3 and S4 show softwired FN and FP on the validation data, and reveal that CAMUS-LQF has the lowest FN rates but highest FP rates of all these variants, while CAMUS-LQW+iter has the lowest FP rates and second lowest FN rates. This is why the average of these errors shows an advantage to CAMUS-LQW+iter over the other methods. To understand why CAMUS-LQF has lower FN but higher FP than CAMUS-LQW, we note that Figure S2 suggests that CAMUS-LQF over-estimates the number of reticulations but CAMUS-LQW does not; given this, CAMUS-LQF would add more reticulate edges than CAMUS-LQW, which would reduce the FN rate but increase the FP rates.

**Table S1.**
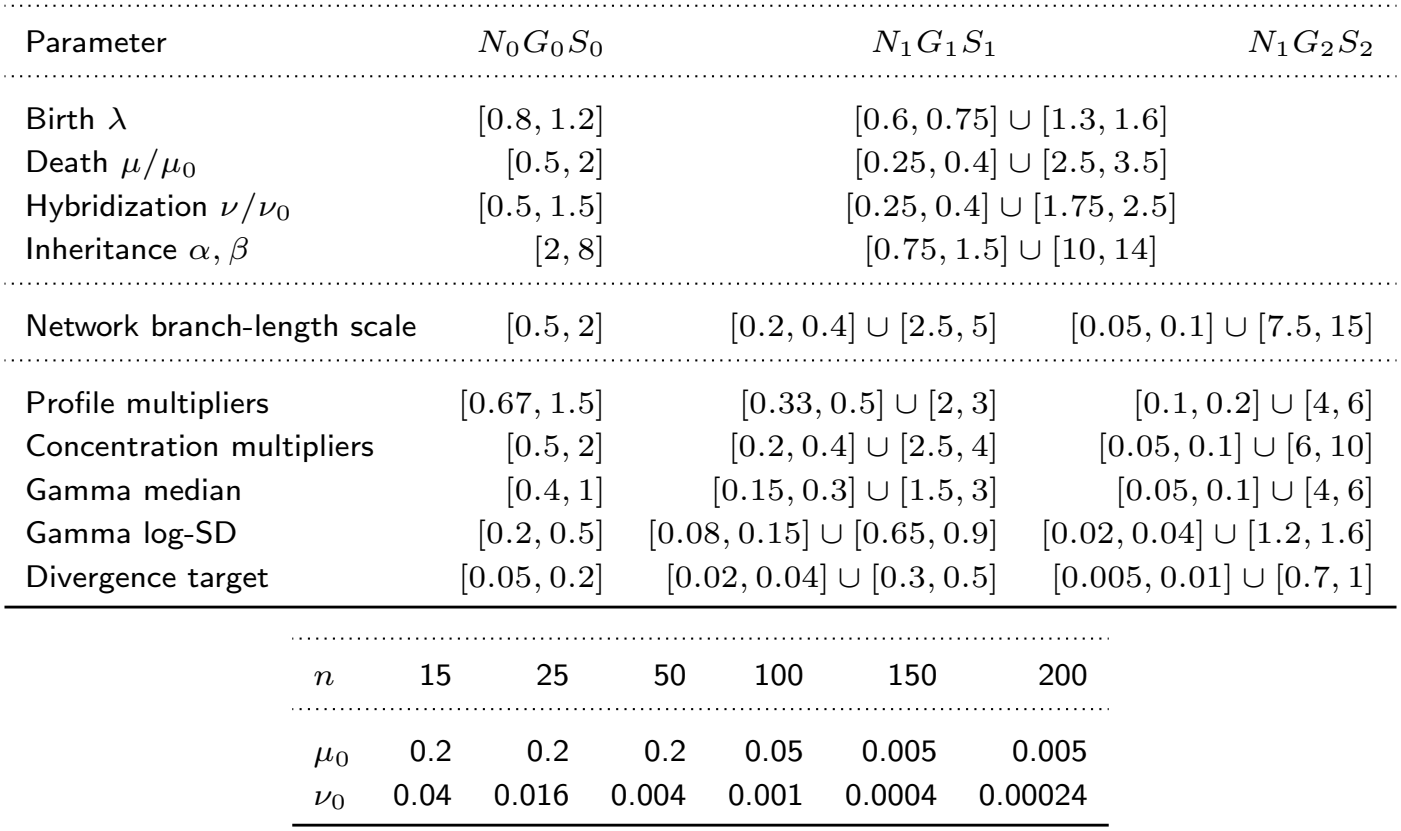
(top) Numeric ranges of generative parameters for different configurations (bottom) Baseline values for death and hybridization rates across different taxa counts.

| Parameter | *N*<sub>0</sub>*G*<sub>0</sub>*S*<sub>0</sub> | *N*<sub>1</sub>*G*<sub>1</sub>*S*<sub>1</sub> | *N*<sub>1</sub>*G*<sub>2</sub>*S*<sub>2</sub> |  |  |  |
|---|---|---|---|---|---|---|
| Birth *λ* | [0.8, 1.2] | [0.6, 0.75] ∪ [1.3, 1.6] |  |  |  |  |
| Death *μ*/*μ*<sub>0</sub> | [0.5, 2] | [0.25, 0.4] ∪ [2.5, 3.5] |  |  |  |  |
| Hybridization *ν*/*ν*<sub>0</sub> | [0.5, 1.5] | [0.25, 0.4] ∪ [1.75, 2.5] |  |  |  |  |
| Inheritance *α*, *β* | [2, 8] | [0.75, 1.5] ∪ [10, 14] |  |  |  |  |
| Network branch-length scale | [0.5, 2] | [0.2, 0.4] ∪ [2.5, 5] | [0.05, 0.1] ∪ [7.5, 15] |  |  |  |
| Profile multipliers | [0.67, 1.5] | [0.33, 0.5] ∪ [2, 3] | [0.1, 0.2] ∪ [4, 6] |  |  |  |
| Concentration multipliers | [0.5, 2] | [0.2, 0.4] ∪ [2.5, 4] | [0.05, 0.1] ∪ [6, 10] |  |  |  |
| Gamma median | [0.4, 1] | [0.15, 0.3] ∪ [1.5, 3] | [0.05, 0.1] ∪ [4, 6] |  |  |  |
| Gamma log-SD | [0.2, 0.5] | [0.08, 0.15] ∪ [0.65, 0.9] | [0.02, 0.04] ∪ [1.2, 1.6] |  |  |  |
| Divergence target | [0.05, 0.2] | [0.02, 0.04] ∪ [0.3, 0.5] | [0.005, 0.01] ∪ [0.7, 1] |  |  |  |
| *n* | 15 | 25 | 50 | 100 | 150 | 200 |
| *μ*<sub>0</sub> | 0.2 | 0.2 | 0.2 | 0.05 | 0.005 | 0.005 |
| *ν*<sub>0</sub> | 0.04 | 0.016 | 0.004 | 0.001 | 0.0004 | 0.00024 |

Comparisons between BROOQS, CAMUS-LQW, and CAMUS-LQW+iter for softwired FN and FP error are shown in Figures S4 and S5. These results show CAMUS-LQW and CAMUS-LQW+iter are very close for FP error but CAMUS-LQW+iter has lower FN error. The comparison to BROOQS depends on the number of species, but CAMUS-LQW+iter has an advantage for FN error over BROOQS and the two methods are close for FP error. CAMUS-LQW often has higher FN error than the other methods.

### Avian dataset analysis

We computed phylogenetic networks for the Avian Phylogenomics Project dataset from [13] using the gene trees available at [29], at wASTRAL’s dataset repository. Specifically, we used the estimated gene trees (using RAxML with bootstrap support) in `biological/gene_trees/avian14k_bs.tre`. We then ran ASTRAL-IV (version 1.23.4.6) on these gene trees to obtain the initial tree given to CAMUS-LQW+iter and BROOQS.

#### BROOQS+ToB(exh)

Computing the ToB using TOB-QMC with default settings (*α* = 10^*−*7^, *β* = 0.95) has a single polytomy of degree 44, thus defining a large 44-component blob and 4 resolved pairs (Figure S8). Resolving the blob using BROOQS yields the phylogenetic network shown in Figure S9. This network has a cycle of length 44, by construction (since it can only replace the polytomy by a cycle).

One possible cause for the large polytomy is the large number of gene trees (around 14*K*) leads to a large polytomy in the ToB, which forces the final level-1 network to have a large cycle. This is the explanation given in [4] for a BROOQS analysis of a different avian biological dataset, which also had a large number of gene trees.

#### CAMUS-LQW+iter

We ran CAMUS-LQW+iter on the same gene trees and ASTRAL tree, allowing five iterations (the default). This also inferred a network with a single cycle, which we show in Figure 4. The cycle length is much shorter in this network than in the BROOQS network.

**Figure 4.**
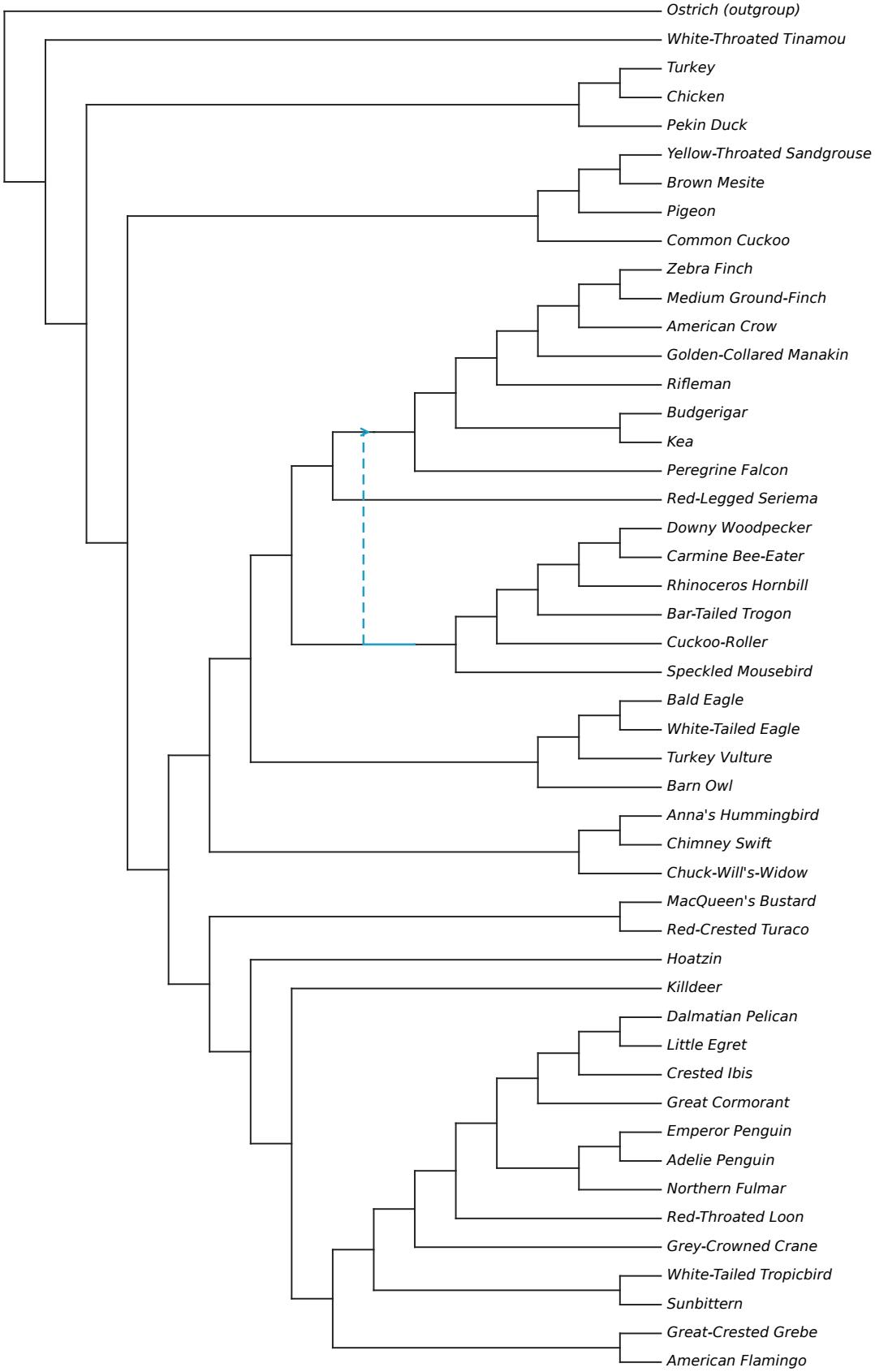
The network produced by CAMUS-LQW+iter with default settings on the Avian Phylogenomics Project dataset from [13] of *∼*14,000 gene trees. In contrast, the BROOQS network has a cycle of length 44. a direct consequence of the TOB having a polytomy of degree 44.

## Additional Tables and Figures

**Table S2.**
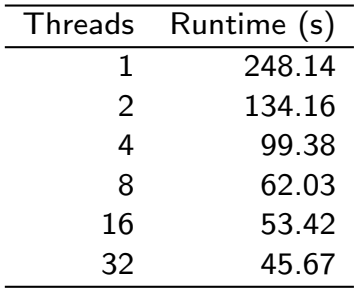
Runtime for the C++ re-implementation of CAMUS-Original on one 201-taxon dataset as number of threads changes.

**Table S3.**
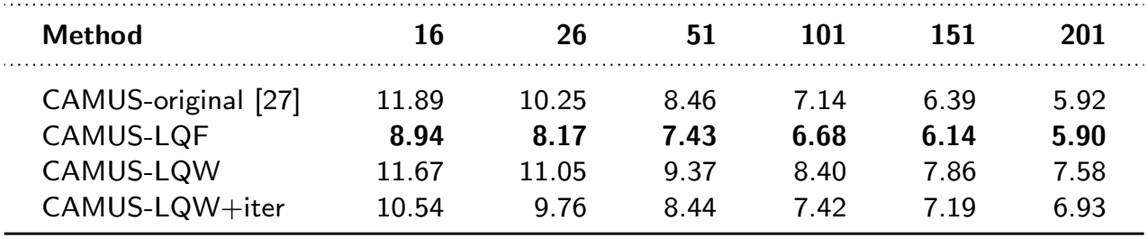
Experiment 1: Average softwired FN (%) for CAMUS variants on the validation data.

**Table S4.**
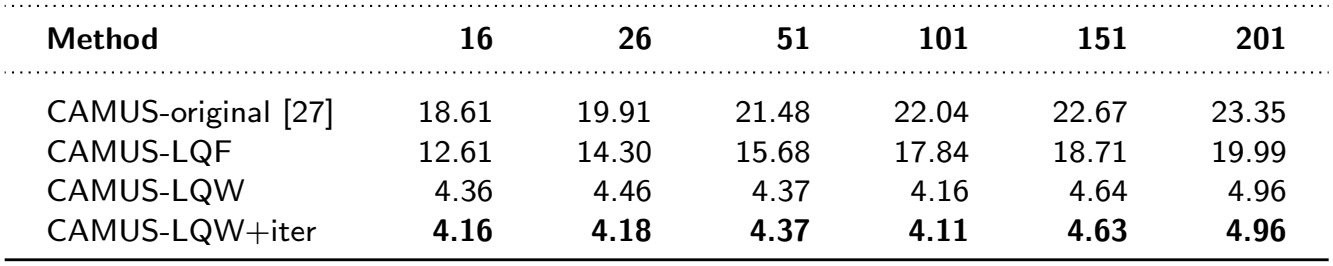
Experiment 1: Average softwired FP (%) for CAMUS variants on the validation data.

**Figure S1.**
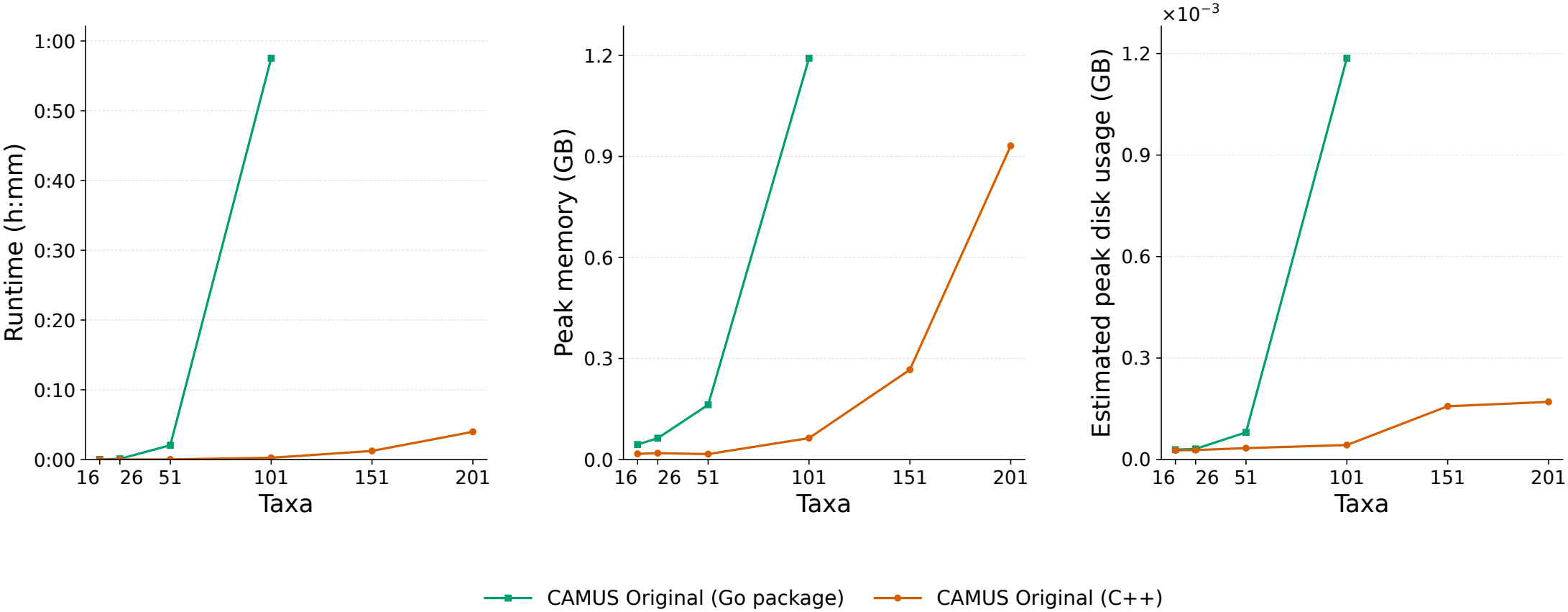
Comparison of computational performance by the original Go implementation and our re-implementation in C++ of CAMUS-original. The Go package is the original implementation from [27, 26], while C++ is our optimized implementation, available at [23]. The peak disk usage is sampled in 5-second intervals. The Go implementation exceeds 1 hour on 151 and 201 taxa, whereas the C++ implementation can finish in under 5 minutes.

**Figure S2.**
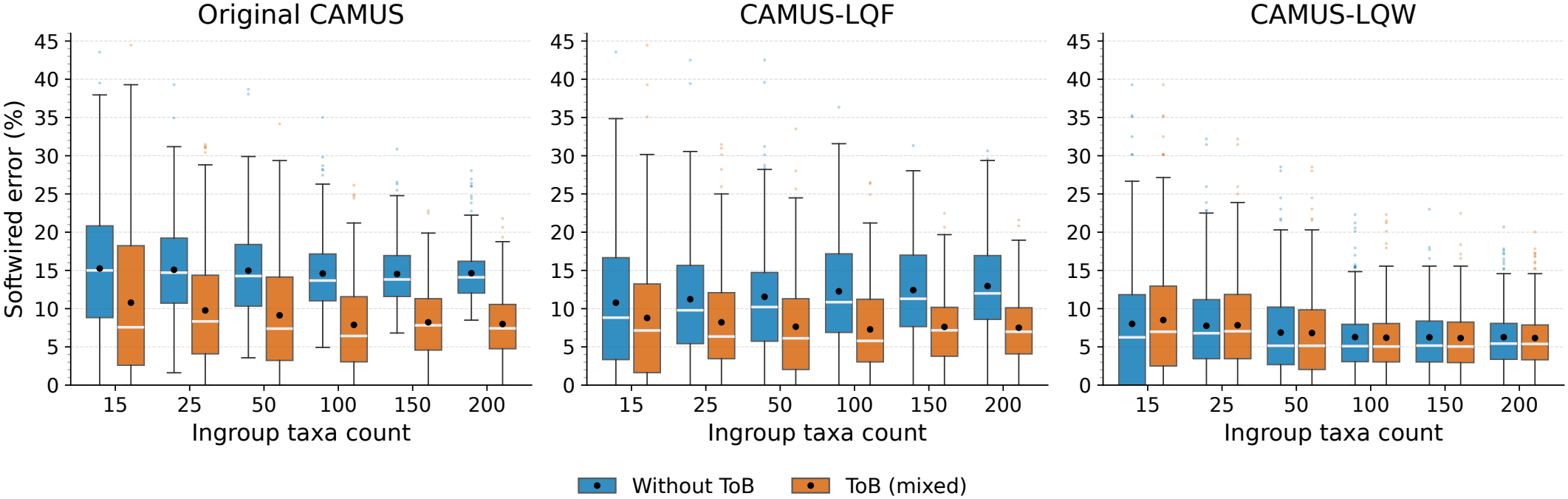
Experiment 1: Impact of using ToB capping on CAMUS-based approaches with all quartets (no quartet sampling) on validation data. There are 200 networks for each ingroup taxa count, except 50, which has 197 networks. The value is the average. The ToB computation used exhaustive mode for 15 to 100 ingroup taxa, then switched to 3f1a mode for 150 and 250 ingroup taxa. The best method is CAMUS-LQW, which does not benefit additionally from capping, indicating that it does not overestimate the number of reticulations. Some additional observations: 1.) LQW improves on LQF, which improves on CAMUS-original. 2.) ToB capping (exhaustive or 3f1a) reduces error substantially for CAMUS-original and CAMUS-LQF, indicating that they overestimate the number of reticulations.

**Figure S3.**
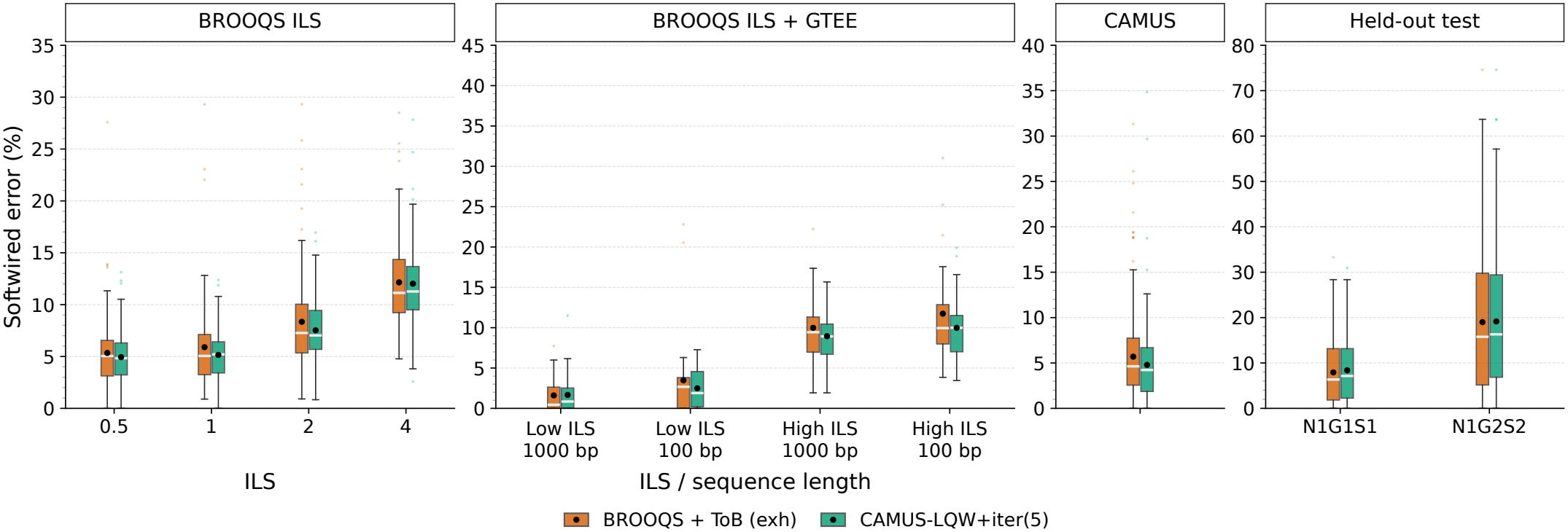
Experiment 3a: Softwired error for BROOQS vs CAMUS-LAW+iter on datasets with at most 100 ingroup species.

**Figure S4.**
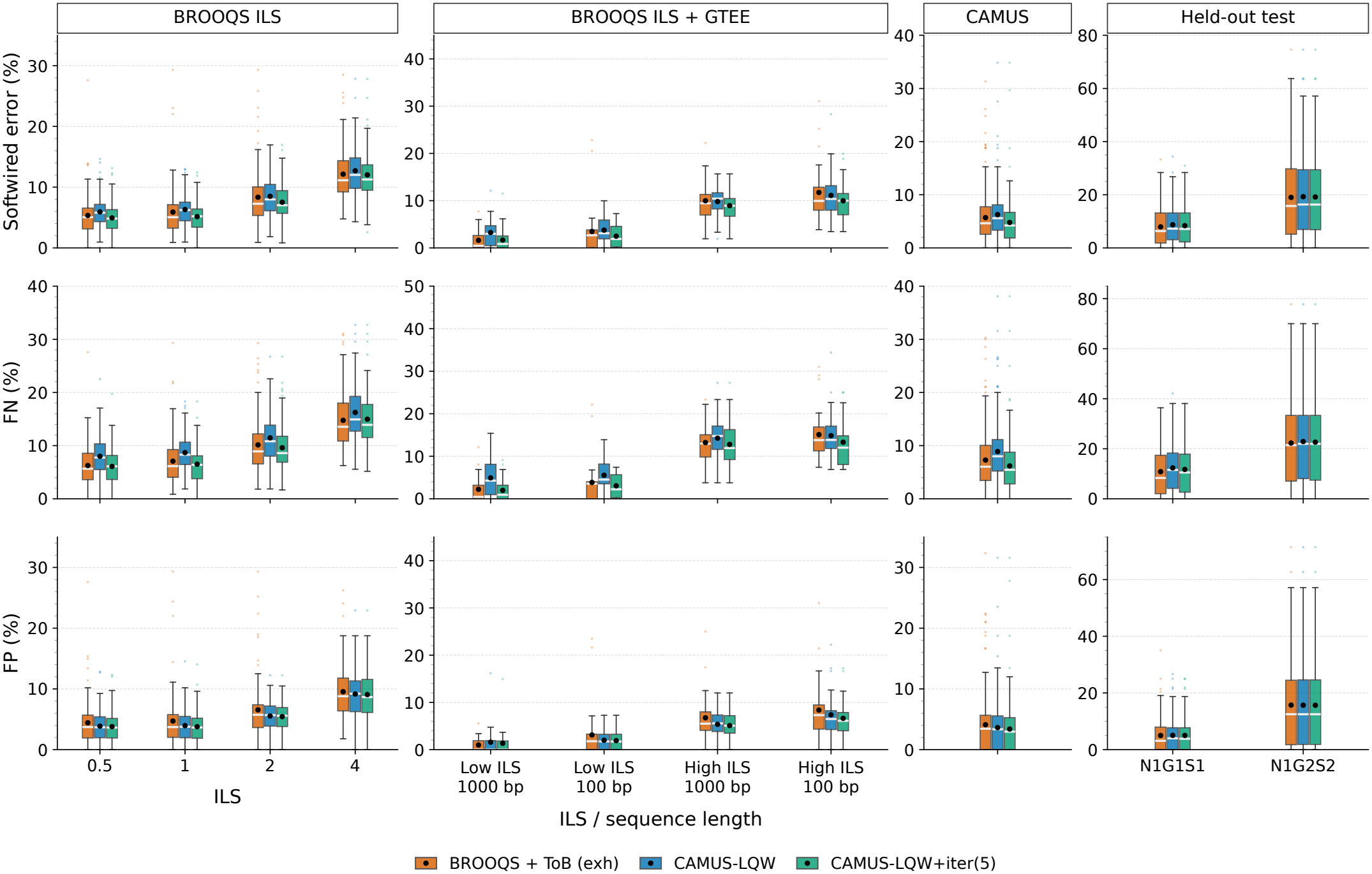
Softwired FN and FP error for BROOQS+ToB(exh), CAMUS-LQW, and CAMUS-LQW+iter on datasets with at most 101 **species** The y-axes change between subfigures.

**Figure S5.**
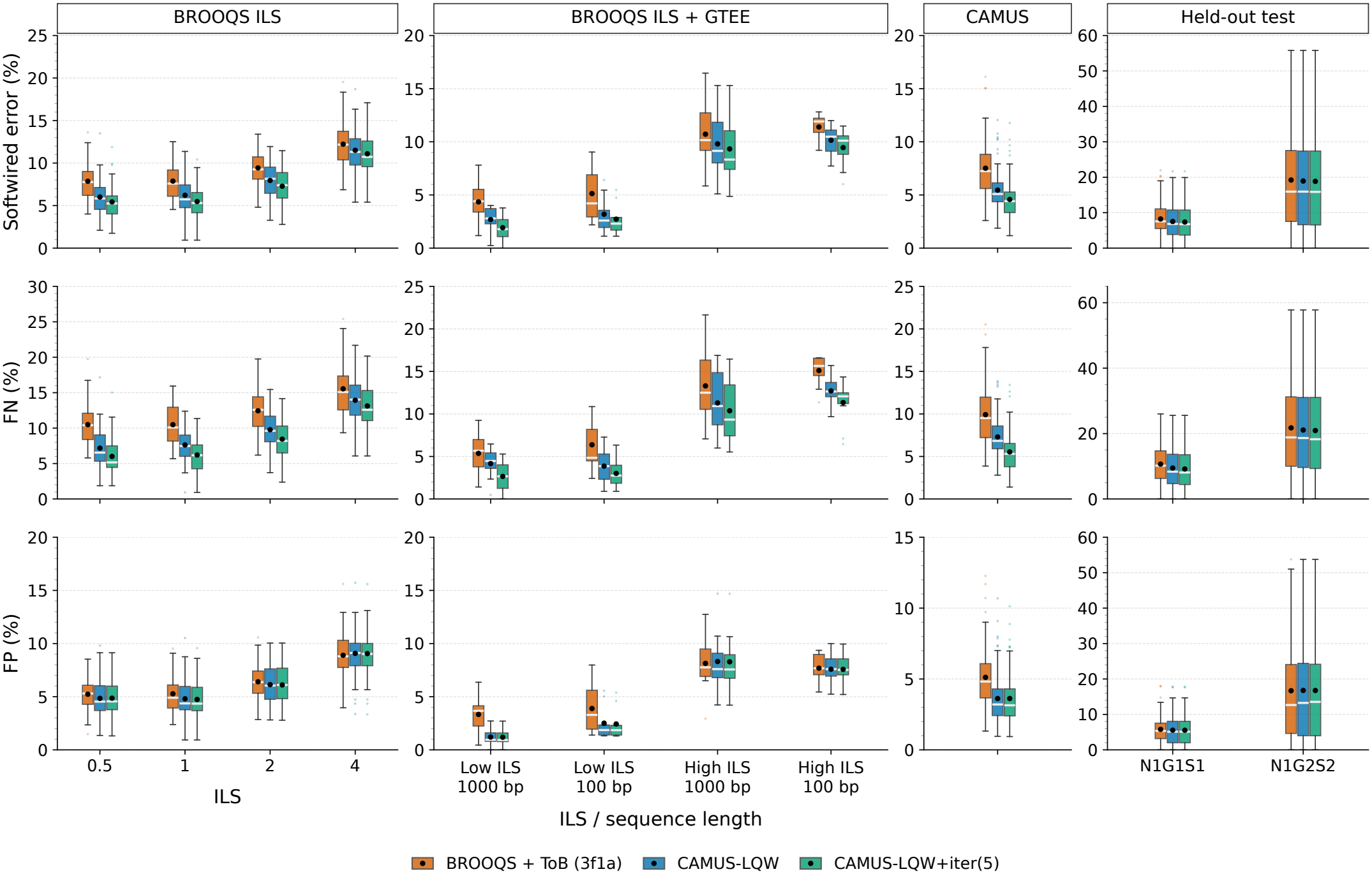
Softwired FN and FP error for BROOQS+ToB(3f1a), CAMUS-LQW, and CAMUS-LQW+iter on datasets with at least 151 **species** The y-axes change between subfigures.

**Figure S6.**
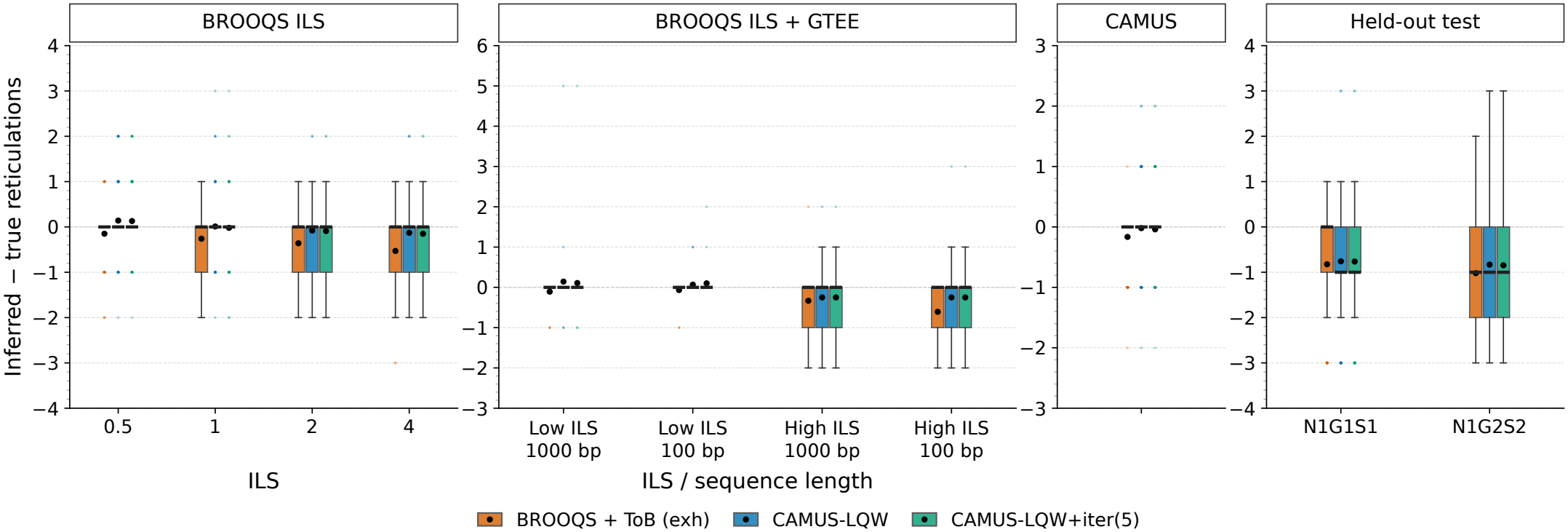
Reticulation count differences between networks inferred using BROOQS+ToB(exh) and CAMUS-LQW variants on datasets with at most 101 species.

**Figure S7.**
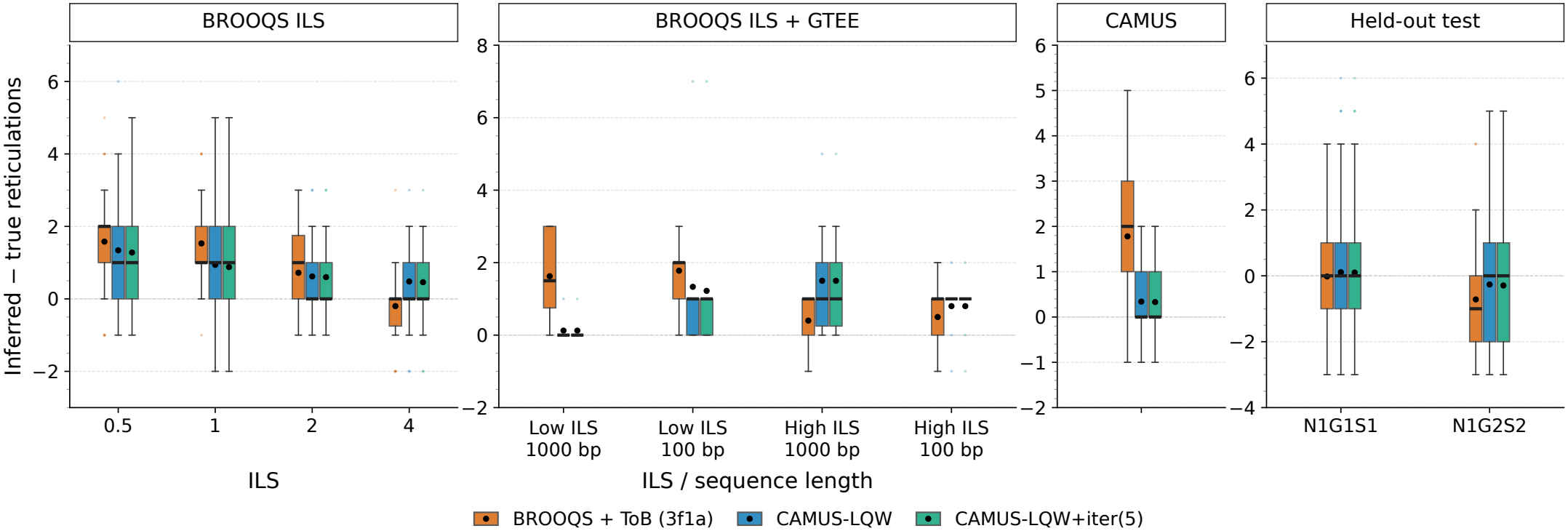
Reticulation count differences between networks inferred using BROOQS+ToB(3f1a) and CAMUS-LQW variants on datasets with at least 151 species.

**Figure S8.**
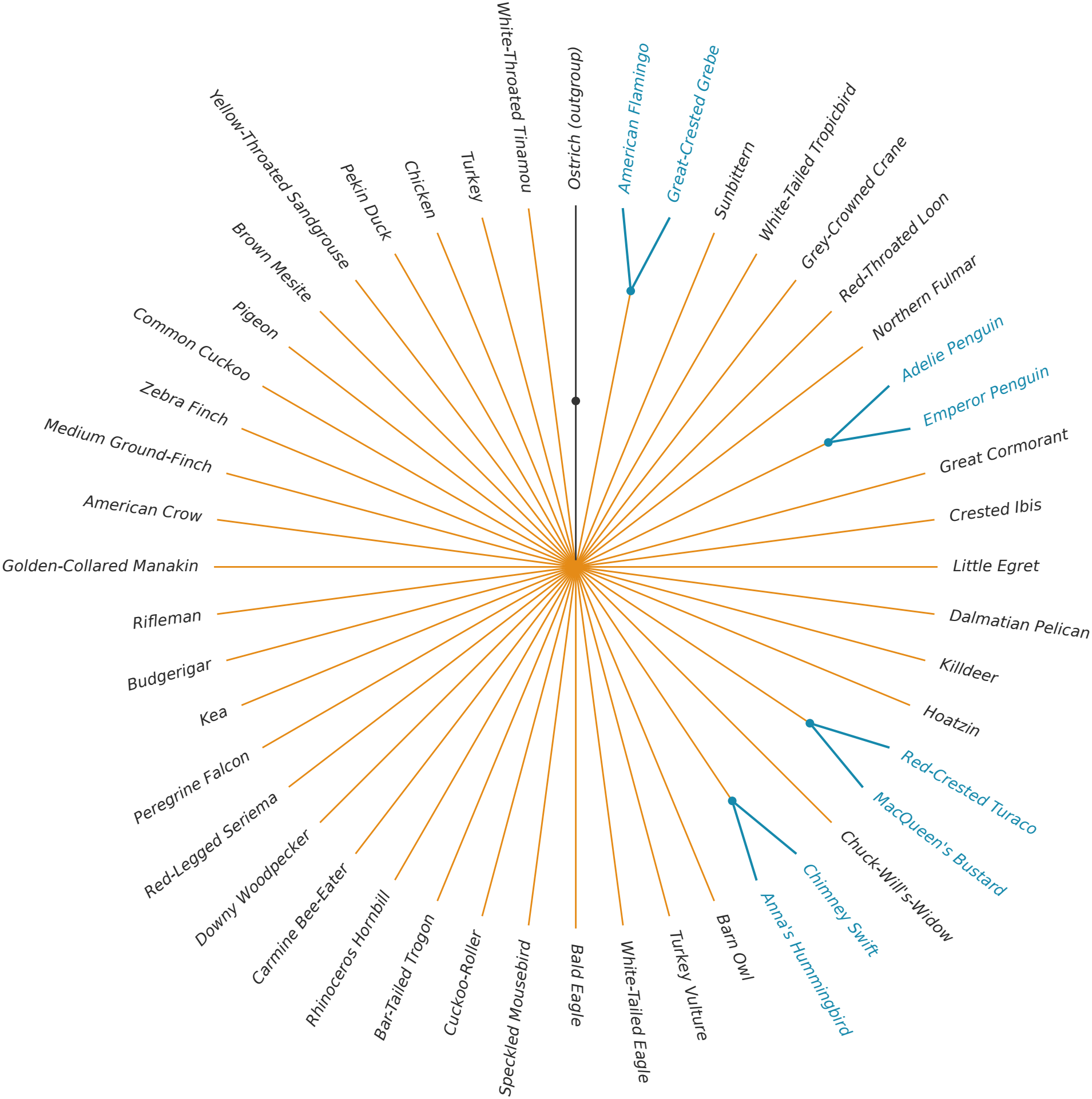
Result of running TOB-QMC with all quartet trees with default settings on the Avian Phylogenomics Project dataset from [13] of *∼*14,000 gene trees.

**Figure S9.**
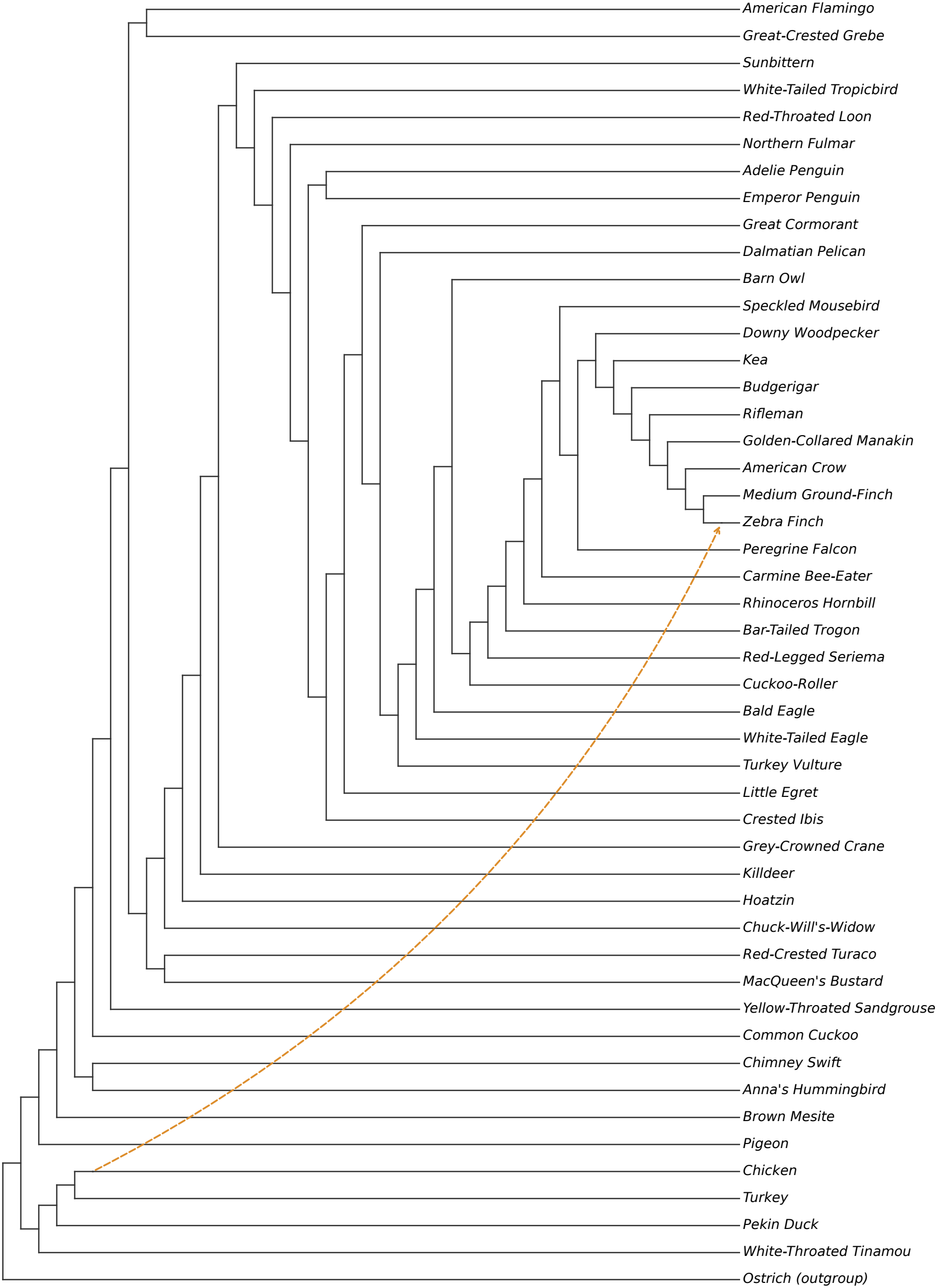
Result of running BROOQS to resolve the Tree of Blobs obtained by TOB-QMC(exh), shown in Figure S8.

## Footnotes

1 This correction was communicated to *Bioinformatics* in early September 2026.

