## Supplementary Materials for "CATNIP: Scalable and Accurate Phylogenetic Network Estimation using a Neural Network and Iteration"

**Table S1 (top) Numeric ranges of generative parameters for different configurations (bottom) Baseline values for death and hybridization rates across different taxa counts.**

| Parameter | $N_0G_0S_0$ | $N_1G_1S_1$ | $N_1G_2S_2$ |
|---|---|---|---|
| Birth $\lambda$ | $[0.8, 1.2]$ | $[0.6, 0.75] \cup [1.3, 1.6]$ | |
| Death $\mu/\mu_0$ | $[0.5, 2]$ | $[0.25, 0.4] \cup [2.5, 3.5]$ | |
| Hybridization $\nu/\nu_0$ | $[0.5, 1.5]$ | $[0.25, 0.4] \cup [1.75, 2.5]$ | |
| Inheritance $\alpha, \beta$ | $[2, 8]$ | $[0.75, 1.5] \cup [10, 14]$ | |
| Network branch-length scale | $[0.5, 2]$ | $[0.2, 0.4] \cup [2.5, 5]$ | $[0.05, 0.1] \cup [7.5, 15]$ |
| Profile multipliers | $[0.67, 1.5]$ | $[0.33, 0.5] \cup [2, 3]$ | $[0.1, 0.2] \cup [4, 6]$ |
| Concentration multipliers | $[0.5, 2]$ | $[0.2, 0.4] \cup [2.5, 4]$ | $[0.05, 0.1] \cup [6, 10]$ |
| Gamma median | $[0.4, 1]$ | $[0.15, 0.3] \cup [1.5, 3]$ | $[0.05, 0.1] \cup [4, 6]$ |
| Gamma log-SD | $[0.2, 0.5]$ | $[0.08, 0.15] \cup [0.65, 0.9]$ | $[0.02, 0.04] \cup [1.2, 1.6]$ |
| Divergence target | $[0.05, 0.2]$ | $[0.02, 0.04] \cup [0.3, 0.5]$ | $[0.005, 0.01] \cup [0.7, 1]$ |

| $n$ | 15 | 25 | 50 | 100 | 150 | 200 |
|---|---|---|---|---|---|---|
| $\mu_0$ | 0.2 | 0.2 | 0.2 | 0.05 | 0.005 | 0.005 |
| $\nu_0$ | 0.04 | 0.016 | 0.004 | 0.001 | 0.0004 | 0.00024 |

shows an advantage to CAMUS-LQW+iter over the other methods. To understand why CAMUS-LQF has lower FN but higher FP than CAMUS-LQW, we note that Figure S2 suggests that CAMUS-LQF over-estimates the number of reticulations but CAMUS-LQW does not; given this, CAMUS-LQF would add more reticulate edges than CAMUS-LQW, which would reduce the FN rate but increase the FP rates.

Comparisons between BROOQS, CAMUS-LQW, and CAMUS-LQW+iter for softwired FN and FP error are shown in Figures S4 and S5. These results show CAMUS-LQW and CAMUS-LQW+iter are very close for FP error but CAMUS-LQW+iter has lower FN error. The comparison to BROOQS depends on the number of species, but CAMUS-LQW+iter has an advantage for FN error over BROOQS and the two methods are close for FP error. CAMUS-LQW often has higher FN error than the other methods.

### Avian dataset analysis

We computed phylogenetic networks for the Avian Phylogenomics Project dataset from [13] using the gene trees available at [29], at wASTRAL's dataset repository. Specifically, we used the estimated gene trees (using RAxML with bootstrap support) in `biological/gene_trees/avian14k_bs.tre`. We then ran ASTRAL-IV (version 1.23.4.6) on these gene trees to obtain the initial tree given to CAMUS-LQW+iter and BROOQS.

#### BROOQS+ToB(exh)

Computing the ToB using TOB-QMC with default settings ($\alpha = 10^{-7}, \beta = 0.95$) has a single polytomy of degree 44, thus defining a large 44-component blob and 4 resolved pairs (Figure S8). Resolving the blob using BROOQS yields the phylogenetic network shown in Figure S9. This network has a cycle of length 44, by construction (since it can only replace the polytomy by a cycle).

One possible cause for the large polytomy is the large number of gene trees (around $14K$) leads to a large polytomy in the ToB, which forces the final level-1 network to have a large cycle. This is the explanation given in [4] for a BROOQS analysis of a different avian biological dataset, which also had a large number of gene trees.

#### CAMUS-LQW+iter

We ran CAMUS-LQW+iter on the same gene trees and ASTRAL tree, allowing five iterations (the default). This also inferred a network with a single cycle, which we show in Figure 4. The cycle length is much shorter in this network than in the BROOQS network.

### Additional Tables and Figures

**Table S2 Runtime for the C++ re-implementation of CAMUS-Original on one 201-taxon dataset as number of threads changes.**

| Threads | Runtime (s) |
|---:|---:|
| 1 | 248.14 |
| 2 | 134.16 |
| 4 | 99.38 |
| 8 | 62.03 |
| 16 | 53.42 |
| 32 | 45.67 |

**Table S3 Experiment 1: Average softwired FN (%) for CAMUS variants on the validation data**

| **Method** | **16** | **26** | **51** | **101** | **151** | **201** |
|:---|---:|---:|---:|---:|---:|---:|
| CAMUS-original [27] | 11.89 | 10.25 | 8.46 | 7.14 | 6.39 | 5.92 |
| CAMUS-LQF | **8.94** | **8.17** | **7.43** | **6.68** | **6.14** | **5.90** |
| CAMUS-LQW | 11.67 | 11.05 | 9.37 | 8.40 | 7.86 | 7.58 |
| CAMUS-LQW+iter | 10.54 | 9.76 | 8.44 | 7.42 | 7.19 | 6.93 |

**Table S4 Experiment 1: Average softwired FP (%) for CAMUS variants on the validation data**

| **Method** | **16** | **26** | **51** | **101** | **151** | **201** |
|:---|---:|---:|---:|---:|---:|---:|
| CAMUS-original [27] | 18.61 | 19.91 | 21.48 | 22.04 | 22.67 | 23.35 |
| CAMUS-LQF | 12.61 | 14.30 | 15.68 | 17.84 | 18.71 | 19.99 |
| CAMUS-LQW | 4.36 | 4.46 | 4.37 | 4.16 | 4.64 | 4.96 |
| CAMUS-LQW+iter | **4.16** | **4.18** | **4.37** | **4.11** | **4.63** | **4.96** |

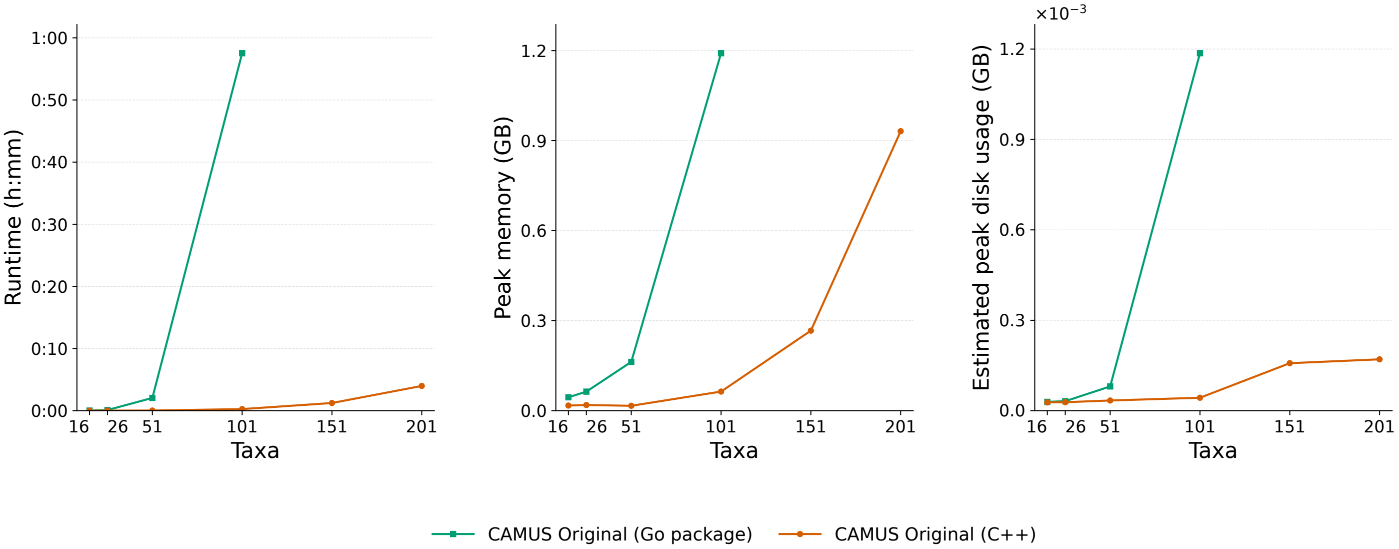


**Figure S1 Comparison of computational performance by the original Go implementation and our re-implementation in C++ of CAMUS-original** The Go package is the original implementation from [27, 26], while C++ is our optimized implementation, available at [23]. The peak disk usage is sampled in 5-second intervals. The Go implementation exceeds 1 hour on 151 and 201 taxa, whereas the C++ implementation can finish in under 5 minutes.

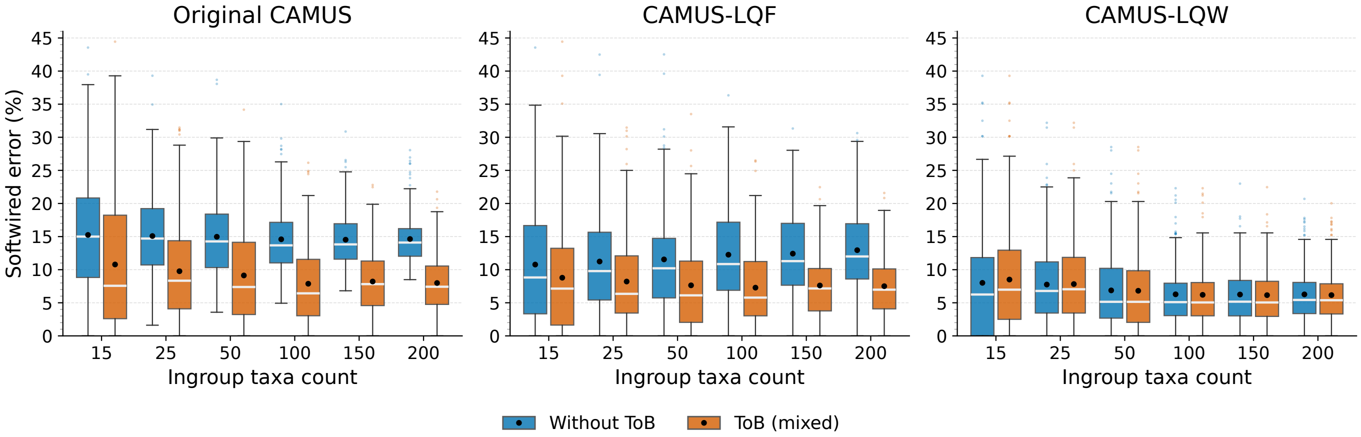


**Figure S2 Experiment 1: Impact of using ToB capping on CAMUS-based approaches with all quartets (no quartet sampling) on validation data.** There are 200 networks for each ingroup taxa count, except 50, which has 197 networks. The value is the average. The ToB computation used exhaustive mode for 15 to 100 ingroup taxa, then switched to 3f1a mode for 150 and 250 ingroup taxa. The best method is CAMUS-LQW, which does not benefit additionally from capping, indicating that it does not overestimate the number of reticulations. Some additional observations: 1.) LQW improves on LQF, which improves on CAMUS-original. 2.) ToB capping (exhaustive or 3f1a) reduces error substantially for CAMUS-original and CAMUS-LQF, indicating that they overestimate the number of reticulations.

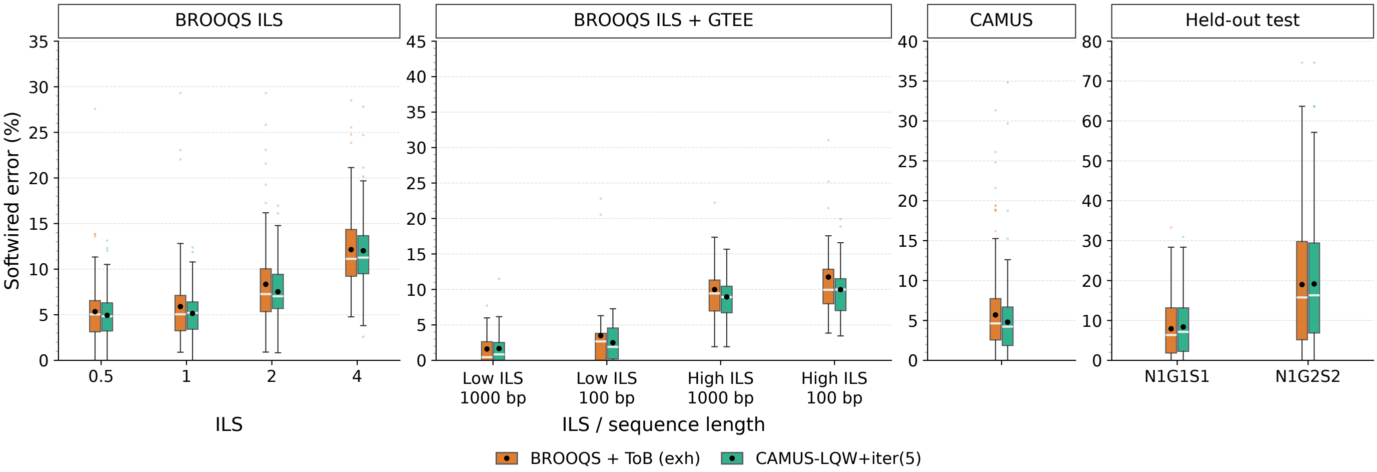


**Figure S3 Experiment 3a: Softwired error for BROOQS vs CAMUS-LAW+iter on datasets with at most 100 ingroup species**

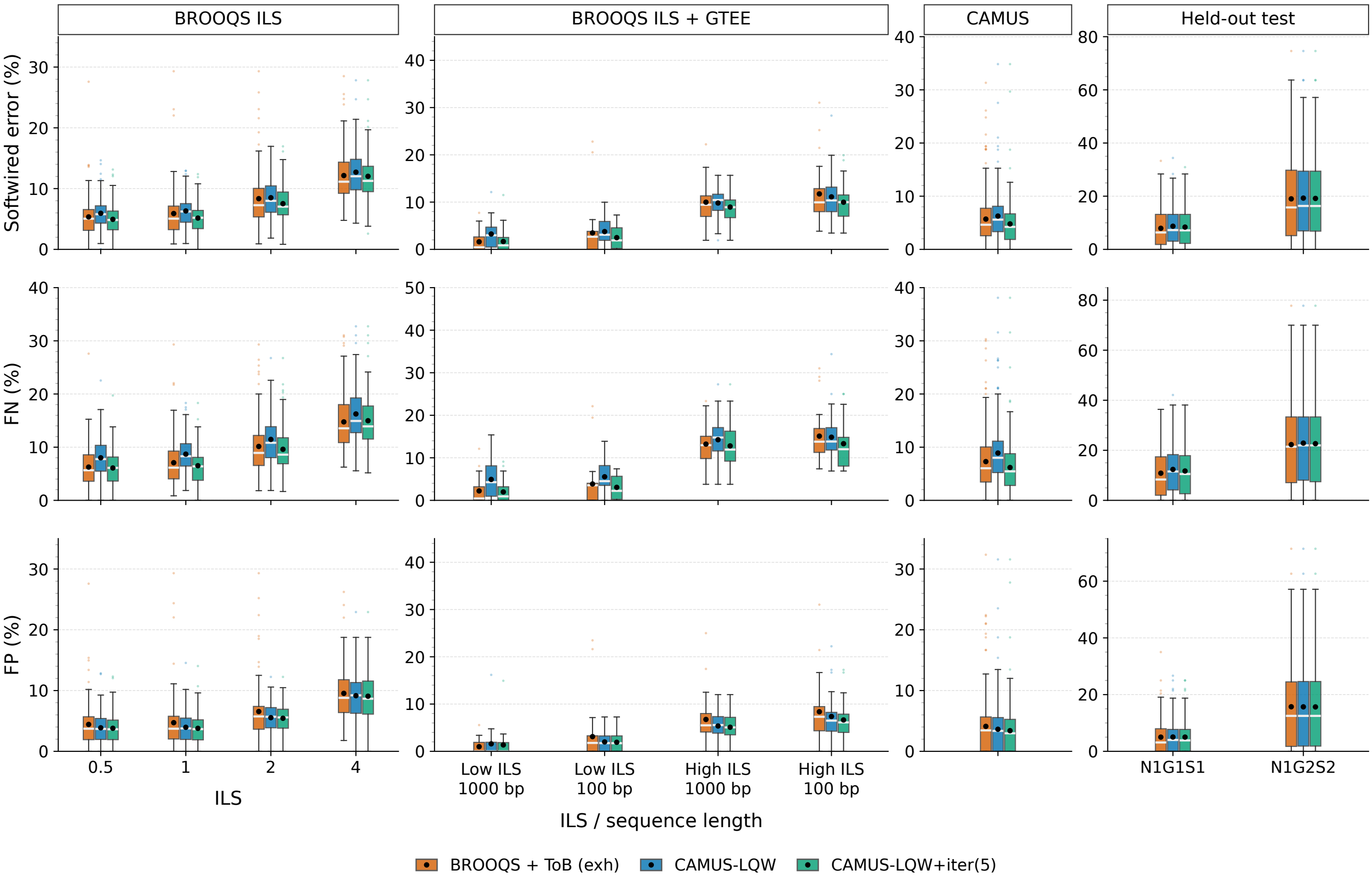


**Figure S4 Softwired FN and FP error for BROOQS+ToB(exh), CAMUS-LQW, and CAMUS-LQW+iter on datasets with at most** $101$ **species** The y-axes change between subfigures.

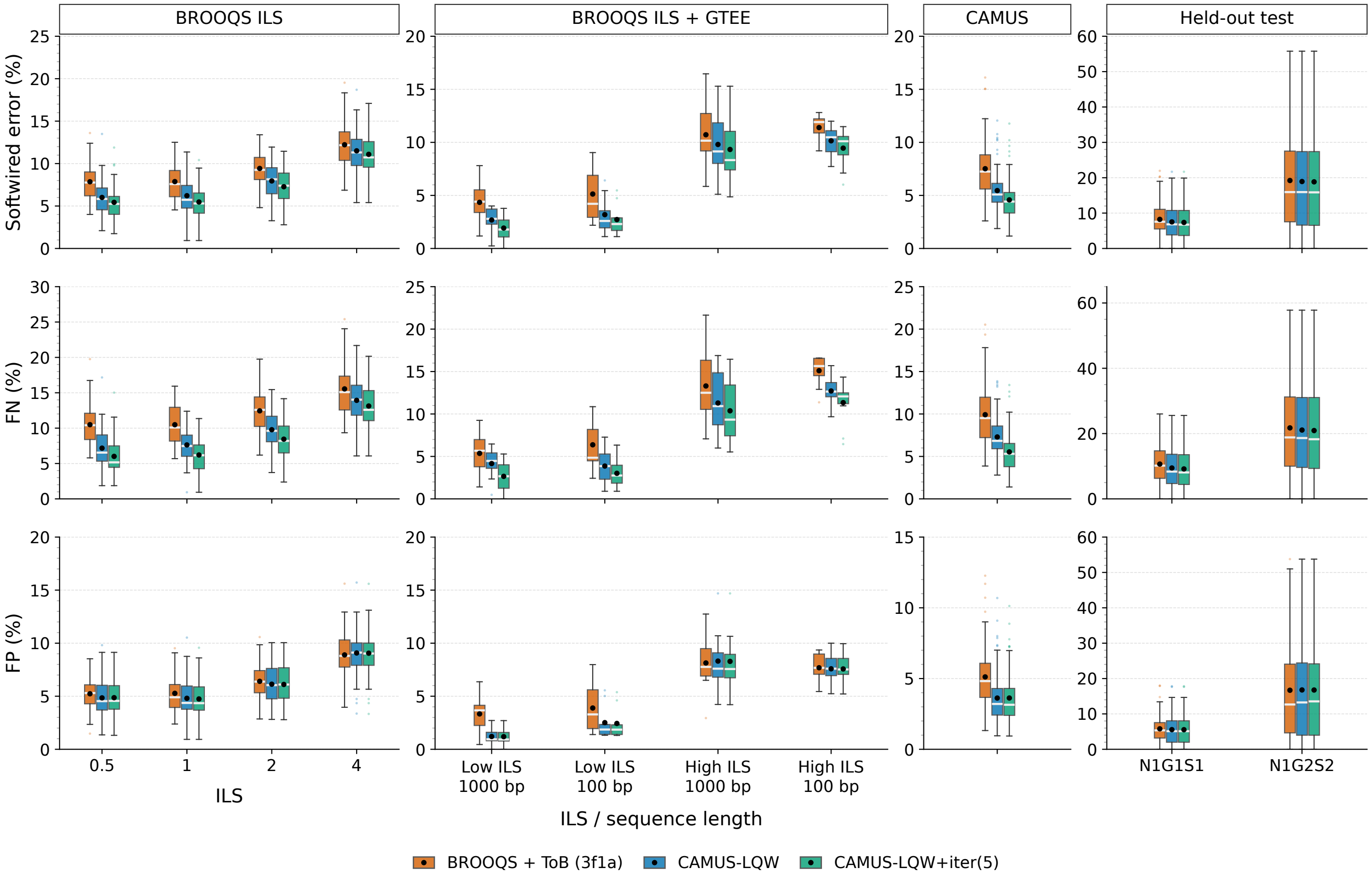


**Figure S5 Softwired FN and FP error for BROOQS+ToB(3f1a), CAMUS-LQW, and CAMUS-LQW+iter on datasets with at least** $151$ **species** The y-axes change between subfigures.

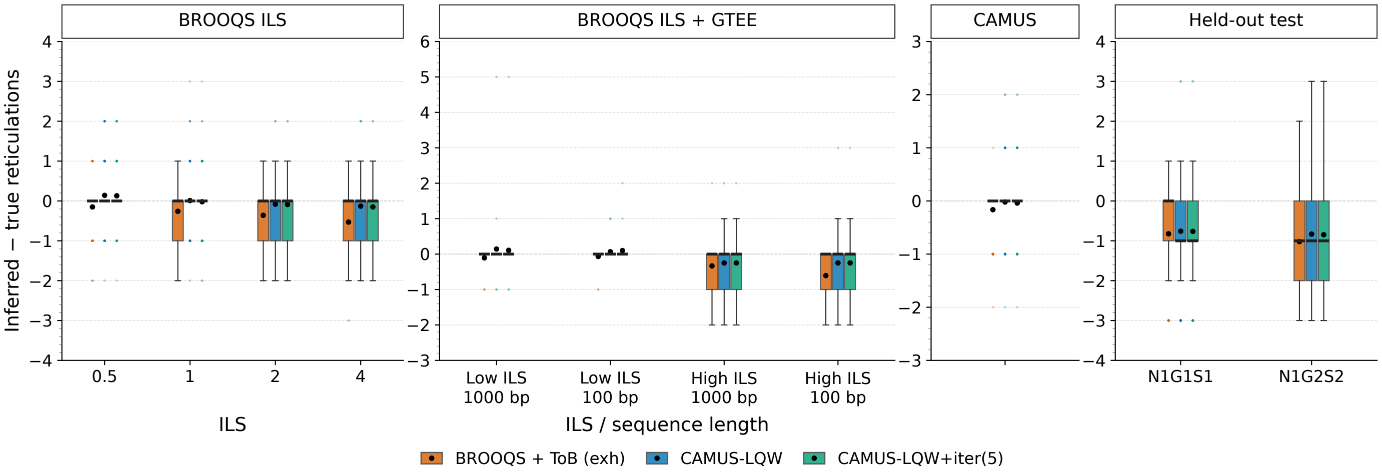


**Figure S6 Reticulation count differences between networks inferred using BROOQS+ToB(exh) and CAMUS-LQW variants on datasets with at most 101 species**

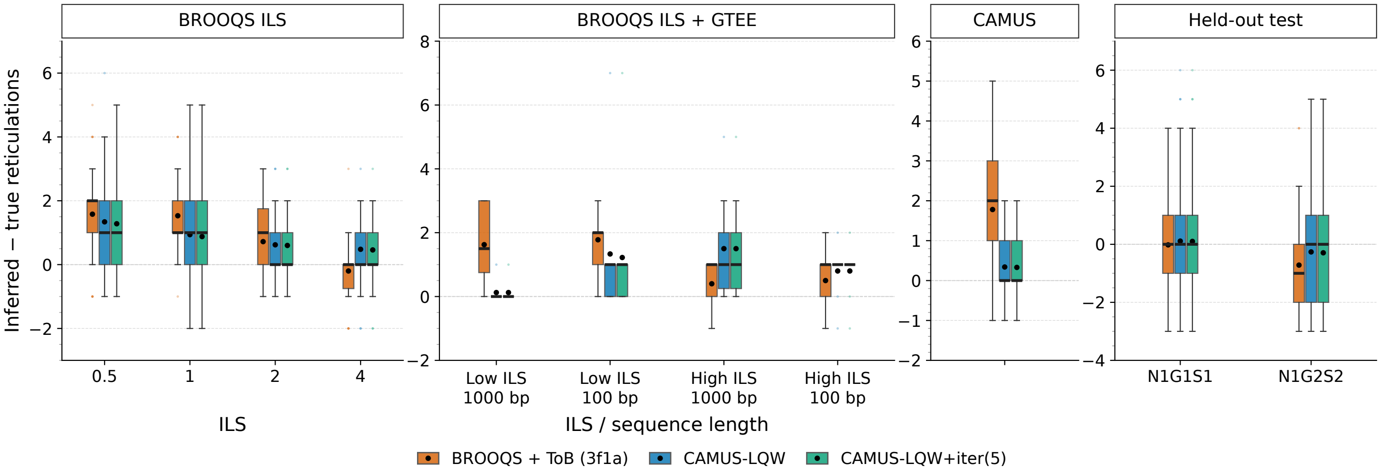


**Figure S7 Reticulation count differences between networks inferred using BROOQS+ToB(3f1a) and CAMUS-LQW variants on datasets with at least 151 species**

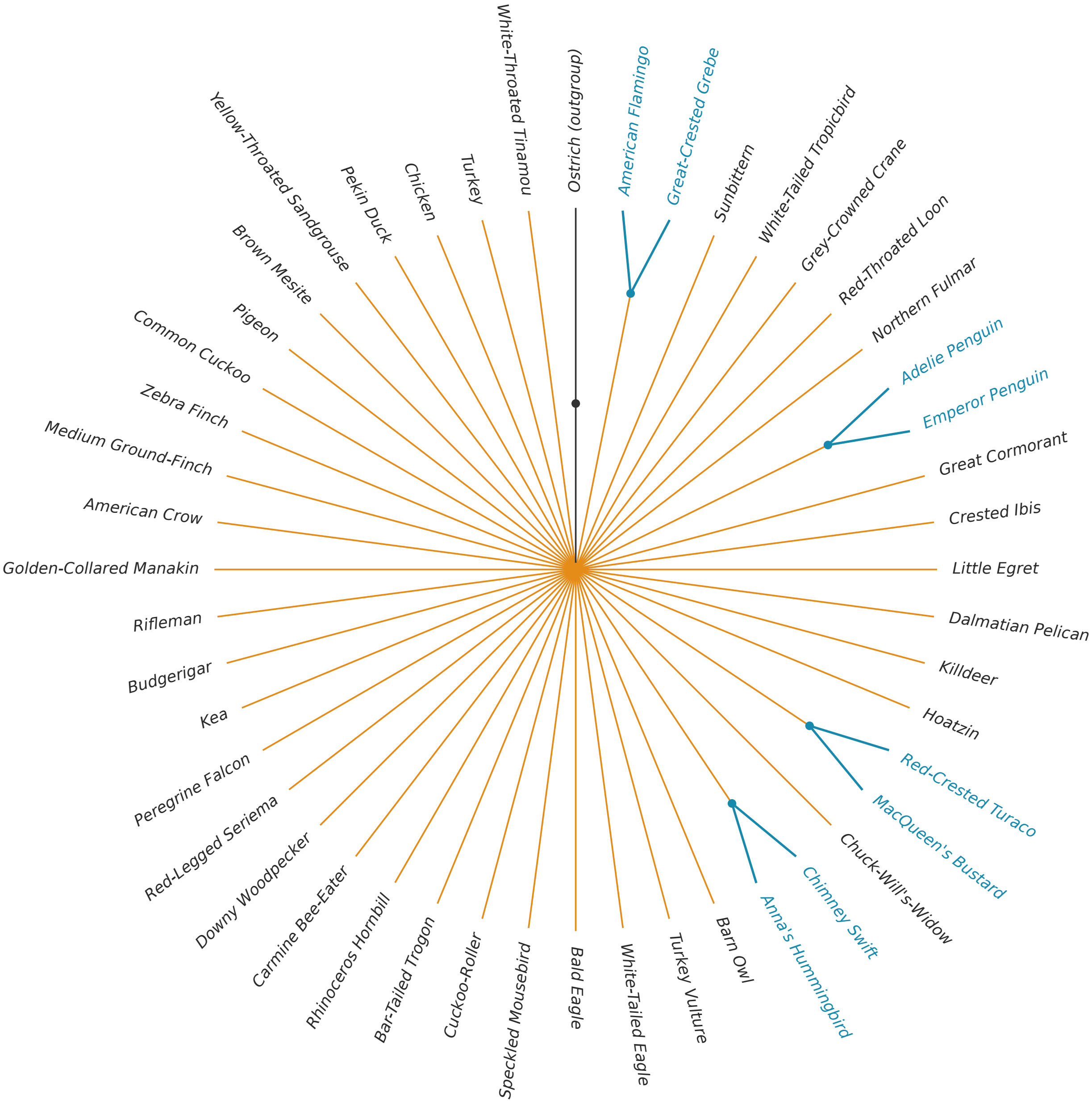


**Figure S8 Result of running TOB-QMC with all quartet trees with default settings on the Avian Phylogenomics Project dataset from [13] of ~14,000 gene trees.**

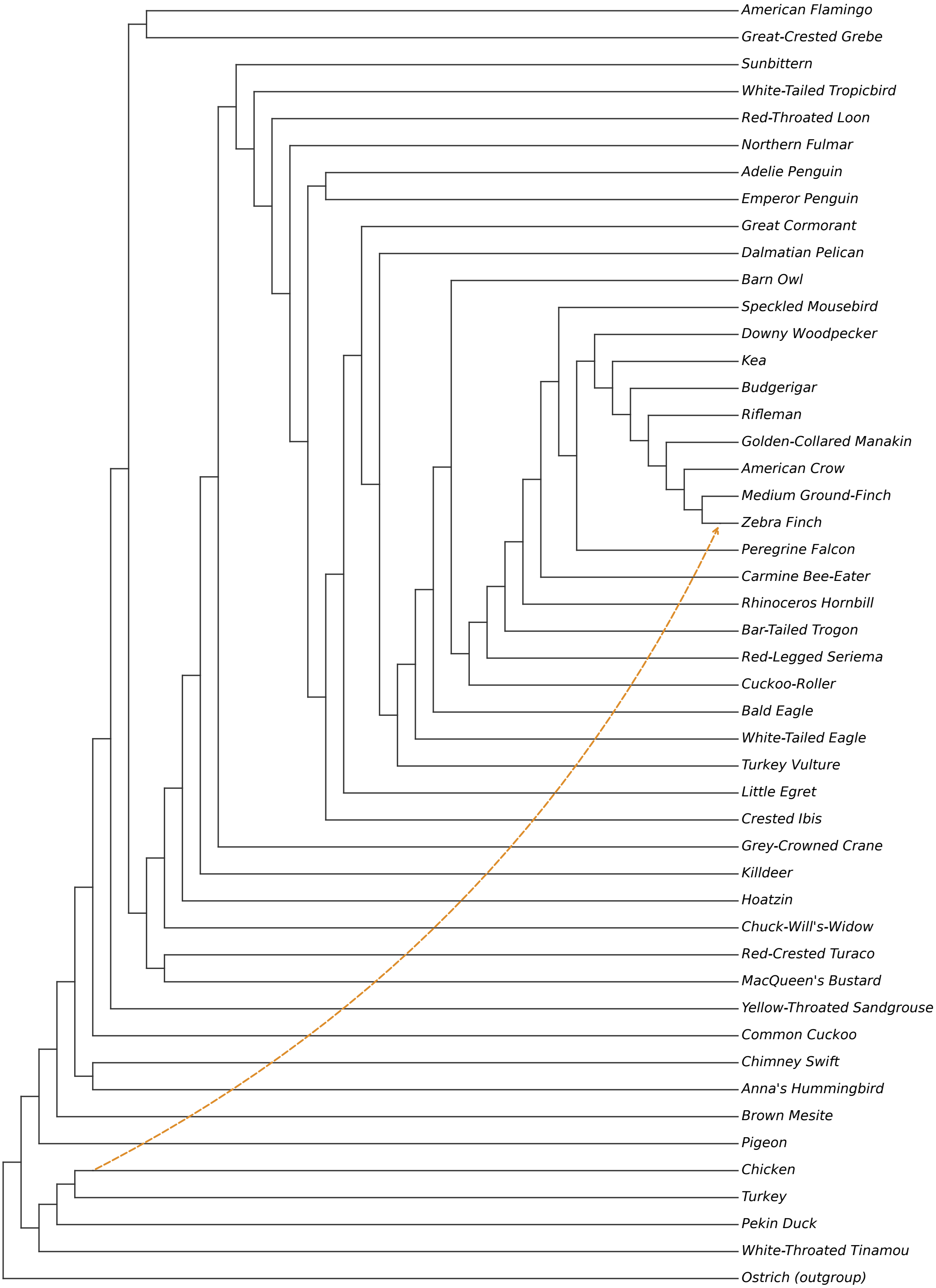


**Figure S9 Result of running BROOQS to resolve the Tree of Blobs obtained by TOB-QMC(exh), shown in Figure S8**
